# Neuronal FLVCR1 loss drives ataxia through impaired choline transport

**DOI:** 10.64898/2026.12.16.772652

**Authors:** Timothy C. Kenny, Junyu Wu, Divya Rajan, Bianca Cotto, Beste Uygur, Nicole L. DelGaudio, Khando Wangdu, Annie Khamhoung, Abi G. Yates, Matteo Gianeselli, Kaizer Kharwala, Alon Millet, Lizi Zhang, Zhaoyue Zhang, Ece Kilic, Eric F. Schmidt, Neeta Roy, Jen-Zen Chuang, Filip K. Swirski, Cameron S. McAlpine, Ching-Hwa Sung, Kevin Cho, Gary J. Patti, Kıvanç Birsoy

## Abstract

Choline is an essential nutrient required for membrane phospholipid synthesis, one-carbon metabolism, and acetylcholine production. Although choline deficiency is primarily linked to hepatic steatosis, tissue specific requirements of choline remain poorly defined. Here, using *in vivo* stable isotope tracing, we quantified choline utilization across diverse mammalian tissues identifying heterogeneous tissue-specific choline metabolism. To directly test the requirement for choline transport in adult tissues, we generated an inducible whole-body knockout of *Flvcr1*, a recently proposed choline transporter. In mice, *Flvcr1* loss globally or selectively in neurons causes severe ataxia accompanied by neuroinflammation, revealing a heightened vulnerability of the nervous system to impaired choline supply. Remarkably, neuronal expression of the presynaptic choline transporter, SLC5A7, rescues motor dysfunction, establishing insufficient choline import as the primary driver of this phenotype. Together, these findings define the systemic organization of choline metabolism *in vivo* and demonstrate that neuronal choline transport is essential for neural homeostasis.

---

Choline, a five-carbon quaternary ammonium cation [(CH_3_)_3_NCH_2_CH_2_OH]^+^, is a pleiotropic metabolite serving as a precursor for membrane phospholipids (phosphatidylcholine, PC and sphingomyelin, SM), the neurotransmitter acetylcholine, and the methyl-donor betaine. In animals, including humans, choline is an essential nutrient that must be obtained from the diet, because endogenous synthesis is insufficient to meet physiological demands^1^. Dietary choline enters systemic circulation and is distributed to organs to support cellular metabolism^2,3^. However, the choline requirements of specific organs and the mechanisms by which tissues acquire choline, either through direct uptake of free choline or through lysosomal processing of choline-containing serum lipids, remain unclear.

To define systemic choline metabolism, we performed *in vivo* isotope tracing in fasted, freely moving mice using intravenous [1,2-^13^C_2_]Choline infusion (Fig. 1A). Plasma labeling rapidly reached steady state with a circulatory turnover flux (F_circ_) of 9.7±0.8 nmol min^-1^g^-1^ (Fig. 1B), comparable to that of several essential amino acids^4^. Circulatory choline flux was higher in males than females (Extended Data Fig. 1A), suggesting sex-dependent differences in systemic demand. Infused [1,2-^13^C_2_]Choline was effectively metabolized, as labeling was detected in plasma betaine, dimethylglycine, and phosphocholine (Extended Data Fig. 1B,C). We then asked to what extent infused [1,2-^13^C_2_]Choline contributes to total choline pools across diverse tissue types. Across more than twenty tissues, fractional choline labeling ranged from 4.9% to 29.4% with the heart exhibiting the highest enrichment (Fig. 1C). Central nervous system tissues (spinal cord, forebrain, hindbrain) displayed lower fractional labeling, consistent with these tissues being amongst those with the largest endogenous choline pools (Extended Data Fig. 1D). Tracing into downstream pathways revealed substantial and tissue-specific incorporation into lipid synthesis (phosphocholine, CDP-choline, glycerophosphocholine), neurotransmitter production (acetylcholine), and 1C metabolism (betaine, dimethylglycine) demonstrating heterogeneous reliance on circulating choline across tissues (Fig. 1D-F; Extended Data Fig. 1E-J). Given widespread utilization of circulating choline by diverse organs, we next asked how tissues respond to impaired choline uptake. Until recently, the molecular identity of a ubiquitously expressed high affinity choline plasma membrane transporter was unknown. We and others^5–9^ subsequently deorphanized FLVCR1 as such a transporter. As constitutive *Flvcr1* deletion is embryonic lethal^8^, we generated a tamoxifen-inducible whole-body knockout mouse (*Flvcr1*^fl/fl^ Rosa26^CreERT2^) (Fig. 2A), achieving efficient recombination across more than twenty tissues in adult mice (Extended Data Fig. 2A-C). *In vivo* [1,2-^13^C_2_]Choline tracing revealed that most tissues depend on FLVCR1 for their uptake of choline (Fig. 2A-C; Extended Data Fig. 2D,E; Supplementary Data Table 1), with *Flvcr1* knockout resulting in reduced synthesis of labeled choline-derived metabolites (Fig. 2C; Extended Data Fig. 2F). Surprisingly, many tissues of *Flvcr1* knockout mice had unchanged or elevated levels of unlabeled choline (Extended Data Fig. 2D), suggesting compensatory mechanisms to maintain choline metabolism in the face of impaired choline transport (Extended Data Fig. 2G). Of note, we found that glycerophosphocholine was depleted in the plasma of *Flvcr1* knockout mice, indicating that tissues with impaired choline transport may rely on glycerophosphocholine as an alternative source of choline (Fig. 2D; Supplementary Data Table 2). Additionally, the choline-derived microbiome-dependent trimethylamine N-oxide (TMAO)^10^, was among the most upregulated plasma metabolites in *Flvcr1* knockout mice (Fig. 2D), raising the possibility that FLVCR1 may also contribute to intestinal choline uptake.

**Figure 1.**
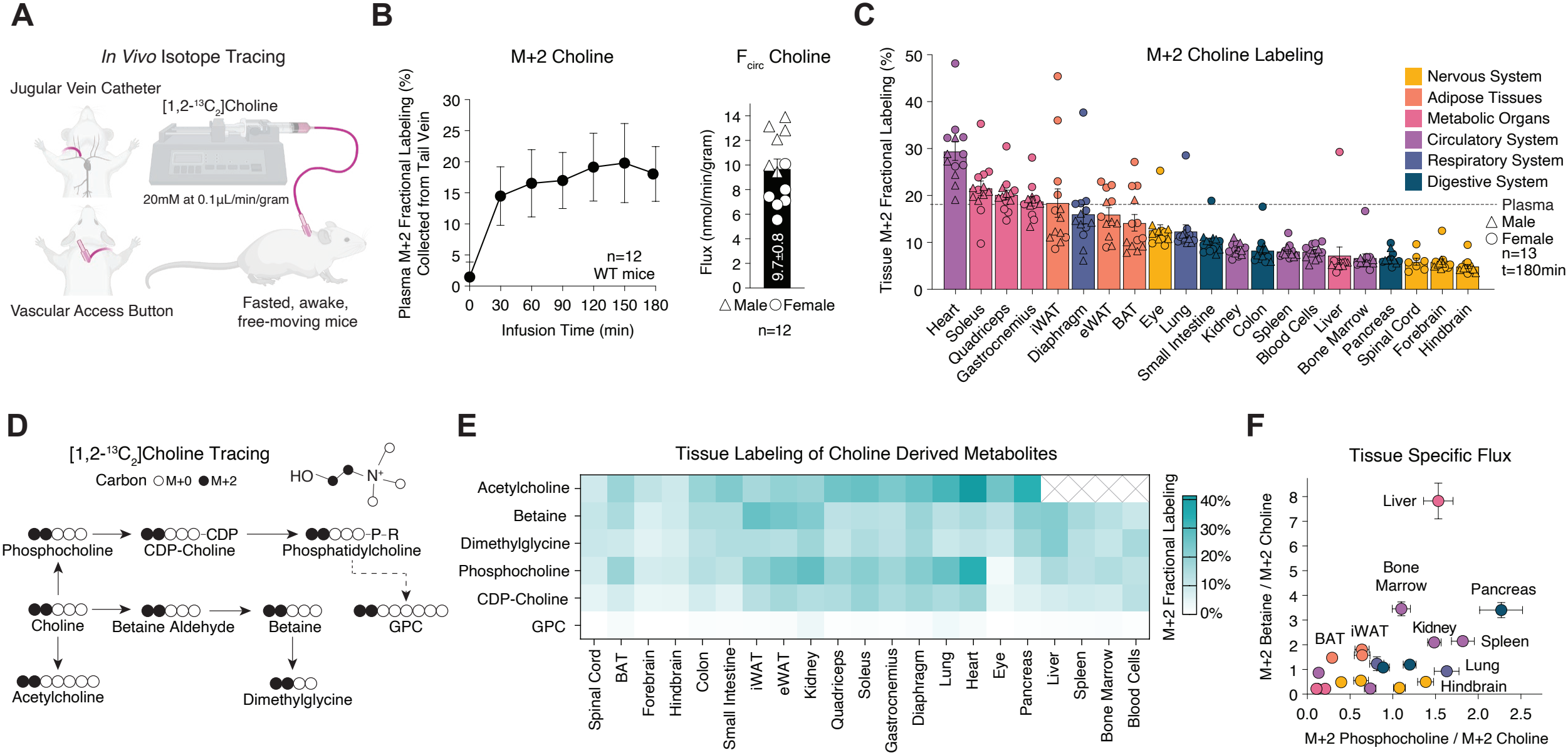
*In vivo* stable isotope tracing maps tissue-specific choline uptake and metabolism across the murine body. **A.** Schematic of *in vivo* isotope tracing with [1,2-^13^C_2_]Choline in mice via jugular vein catheter and vascular access button. **B.** Fractional labeling of M+2 choline in the plasma of wildtype C57BL/6 mice infused with M+2 choline at indicated timepoints. Mean ± Standard Deviation. F_circ_Choline calculated from t=180 min. Mean ± Standard Error of the Mean. n=12 mice, 6 male, 6 female, unless noted. t=30 minutes n=11 mice, 5 male, 6 female. **C.** Fractional labeling of M+2 choline in tissues of wildtype C57BL/6 mice after 180 minutes of intravenous infusion of M+2 choline. Mean ± Standard Error of the Mean. n=13 mice, 6 male, 7 female, unless noted. Spinal cord only collected from female mice (n=7). eWAT n=12 mice, 6 male, 6 female. Plasma fractional labeling at t =180 min from B, n=12 plotted for reference. BAT = brown adipose tissue. iWAT = inguinal white adipose tissue. eWAT = epididymal white adipose tissue. **D.** Schematic of isotopologue labeling from M+2 choline. CDP = cytidine diphosphate. GPC = glycerophosphocholine. **E.** Fractional labeling of M+2 metabolites across tissues of wildtype C57BL/6 mice after 180 minutes of intravenous infusion of M+2 choline. Data represented as mean of all mice for a given tissue and choline-derived metabolite. n=13 mice, 6 male, 7 female, unless noted. Spinal cord only collected from female mice (n=7). eWAT n=12 mice, 6 male, 6 female. X indicates M+2 labeling not detected. **F.** Phosphocholine and betaine flux in tissues of wildtype C57BL/6 mice after 180 minutes of intravenous infusion of M+2 choline. Mean ± Standard Error of the Mean. n=13 mice, 6 male, 7 female, unless noted. Spinal cord only collected from female mice (n=7). eWAT n=12 mice, 6 male, 6 female.

**Figure 2.**
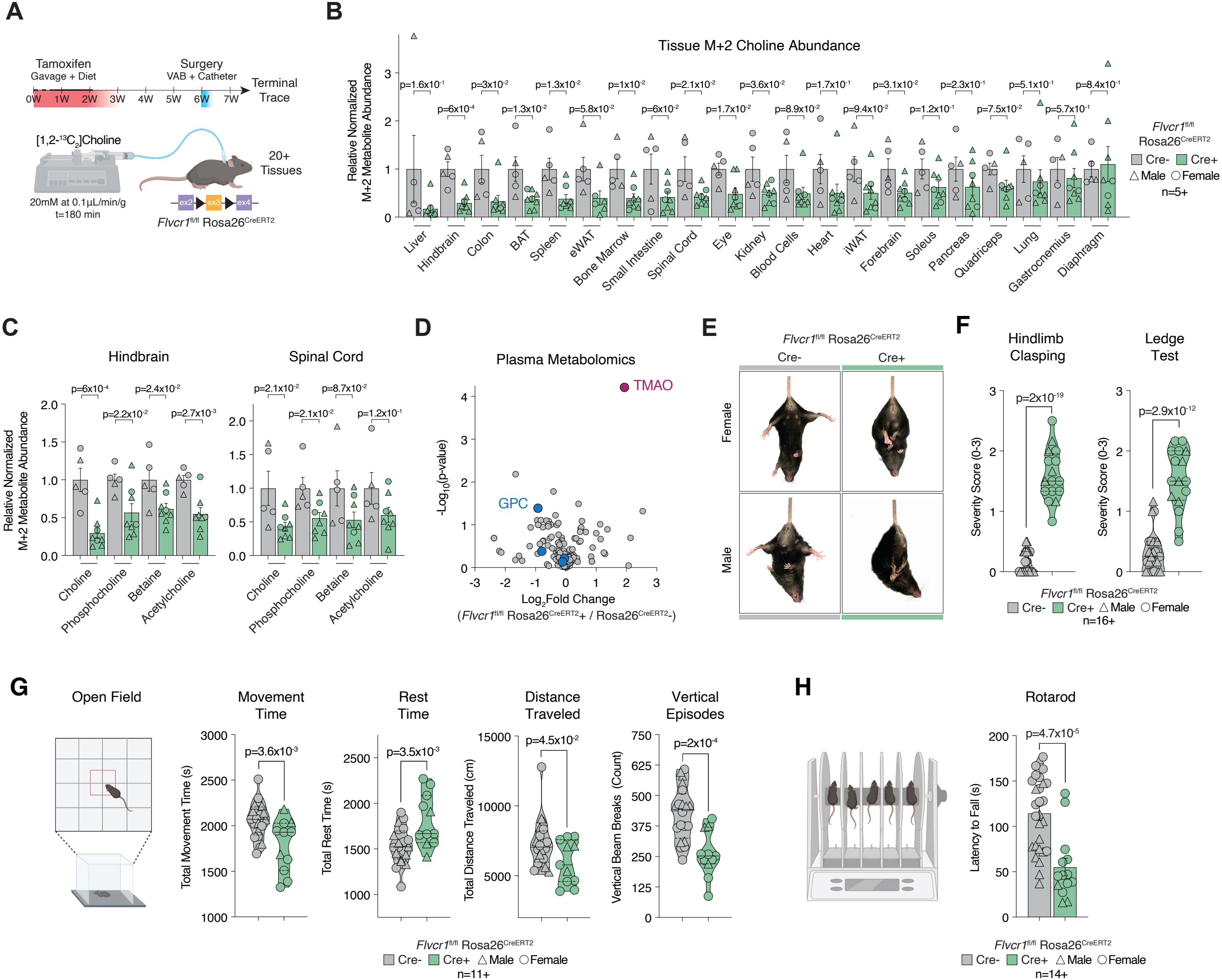
Free choline is a physiological substrate of FLVCR1 and its deletion causes motor ataxia in mice. **A.** Schematic and timeline for *in vivo* isotope tracing with [1,2-^13^C_2_]Choline following tamoxifen-induced Cre recombination and surgery to implant VAB (vascular access button) and jugular vein catheter. **B.** Relative M+2 choline abundance in tissues of *Flvcr1*^fl/fl^ Rosa26^CreERT2^ mice after 180 minutes of intravenous infusion of M+2 Choline. Mean ± Standard Error of the Mean. Statistical significance determined by two-tailed unpaired t-test. Cre-: n=5 mice, 2 male, 3 female. Cre+: n=8 mice, 6 male, 2 female, unless noted. eWAT Cre+: n=6 mice, 4 male, 2 female. BAT = brown adipose tissue. iWAT = inguinal white adipose tissue. eWAT = epididymal white adipose tissue. **C.** Relative M+2 abundance of choline and downstream metabolites in the hindbrain and spinal cord of *Flvcr1*^fl/fl^ Rosa26^CreERT2^ mice after 180 minutes of intravenous infusion of M+2 Choline. Mean ± Standard Error of the Mean. Statistical significance determined by two-tailed unpaired t-test. Cre-: n=5 mice, 2 male, 3 female. Cre+: n=8 mice, 6 male, 2 female. **D.** Targeted polar metabolite profiling of plasma of fasted *Flvcr1*^fl/fl^ Rosa26^CreERT2^ mice. Volcano plot of Log_2_fold change in metabolite abundance vs. -log_10_(p-value) determined by Welch’s two-sided t-test. Cre-: n=5 mice, 3 male, 2 female. Cre+: n=7 mice, 2 male, 5 female. GPC: glycerophosphocholine. TMAO: trimethylamine N-oxide. Choline, betaine, and phosphocholine highlighted in blue but not labeled. **E.** Representative images of *Flvcr1*^fl/fl^ Rosa26^CreERT2^ mice suspended from the tail during a hindlimb clasping test after tamoxifen administration. **F.** Quantification of severity scores from hindlimb clasping and ledge tests performed on *Flvcr1*^fl/fl^ Rosa26^CreERT2^ mice after tamoxifen administration. Data represented by truncated violin plots showing all data points with the median and first/third quartiles displayed as solid and dotted lines, respectively. Statistical significance determined by two-tailed unpaired t-test. Cre-: n=28 mice, 15 male, 13 female. Cre+: n=16 mice, 5 male, 11 female. **G.** Schematic of open field test and quantification of assay parameters from tests performed on *Flvcr1*^fl/fl^ Rosa26^CreERT2^ mice after tamoxifen administration. Data represented by truncated violin plots showing all data points with the median and first/third quartiles displayed as solid and dotted lines, respectively. Statistical significance determined by two-tailed unpaired t-test. Cre-: n=20 mice, 9 male, 11 female. Cre+: n=11 mice, 3 male, 8 female. **H.** Schematic of rotarod test and quantification of rotarod performance in *Flvcr1*^fl/fl^ Rosa26^CreERT2^ mice after tamoxifen administration (max latency to fall of 180 seconds). Mean ± Standard Error of the Mean. Statistical significance determined by two-tailed unpaired t-test. Cre-: n=28 mice, 15 male, 13 female. Cre+: n=14 mice, 3 male, 11 female.

We next examined the physiological consequences of loss of FLVCR1-mediated choline transport in adult mice. Conditional whole body *Flvcr1* knockout mice were viable with no overt changes in bodyweight 10 weeks after tamoxifen excretion (Extended Data Fig. 3A). At this timepoint, however, we observed striking defects in the motor coordination of *Flvcr1* knockout mice. Specifically, we observed clinical signs of ataxia^11^ as defined by hindlimb clasping and poor performance on a ledge test (Fig. 2E, F; Supplemental Video 1). Additional phenotyping including an open field test further indicated that *Flvcr1* knockout mice had impaired locomotor activity and behavior (Fig. 2G, Extended Data Fig. 3B). Rotarod performance was markedly impaired (Fig. 2H), whereas muscle strength and sensory function were preserved (Extended Data Fig. 3C,D), indicating a primary coordination defect. These phenotypes were specific to *Flvcr1* deletion as tamoxifen treated *Flvcr1*^wt/wt^ Rosa26^CreERT2^ controls displayed no signs of ataxia (Extended Data Fig. 3E-G).

Given the prominent ataxia observed in conditional *Flvcr1* knockout mice, we next tested whether neuronal loss of *Flvcr1* is sufficient to drive this phenotype. To selectively delete *Flvcr1* in central nervous system (CNS) neurons, we infected *Flvcr1*^fl/fl^ mice with a Cre-harboring adeno-associated virus engineered for efficient CNS transduction under a neuron-specific promoter (AAV-PHP.eB-Syn1-Cre or GFP control)(Fig. 3A). This approach achieved robust recombination across the forebrain, cerebellum, and spinal cord (Extended Data Fig. 3H). Strikingly, CNS neuron-specific *Flvcr1* deletion recapitulated the ataxia observed in whole-body knockout mice (Fig. 3B-D; Supplementary Video 2). The ataxia of CNS-neuron *Flvcr1* knockout mice is so severe that mice lose a significant portion of their bodyweight (∼20%) with most presenting as moribund (Extended Data Fig. 3I; Supplementary Video 2). Notably the ataxia observed in whole body or CNS-neuron specific *Flvcr1* knockout mice resembles posterior column ataxia with retinitis pigmentosa (PCARP), a rare autosomal recessive disorder caused by missense variants in FLVCR1^12–18^. Although retinal degeneration was not evident, conditional whole body *Flvcr1* knockout mice exhibited signs of retinal stress, as indicated by GFAP^+^ reactive glial fibers, and outer retinal injury, as indicated by increased subretinal Iba1^+^ microglia (Extended Data Fig. 4A-C), consistent with recent retina- and rod-specific *Flvcr1* knockout models^19^. Previous reports have implicated FLVCR1 in hematopoiesis^20–23^, however we detected no abnormalities in erythropoiesis or peripheral blood counts in our models (Extended Data Fig. 4D).

**Figure 3.**
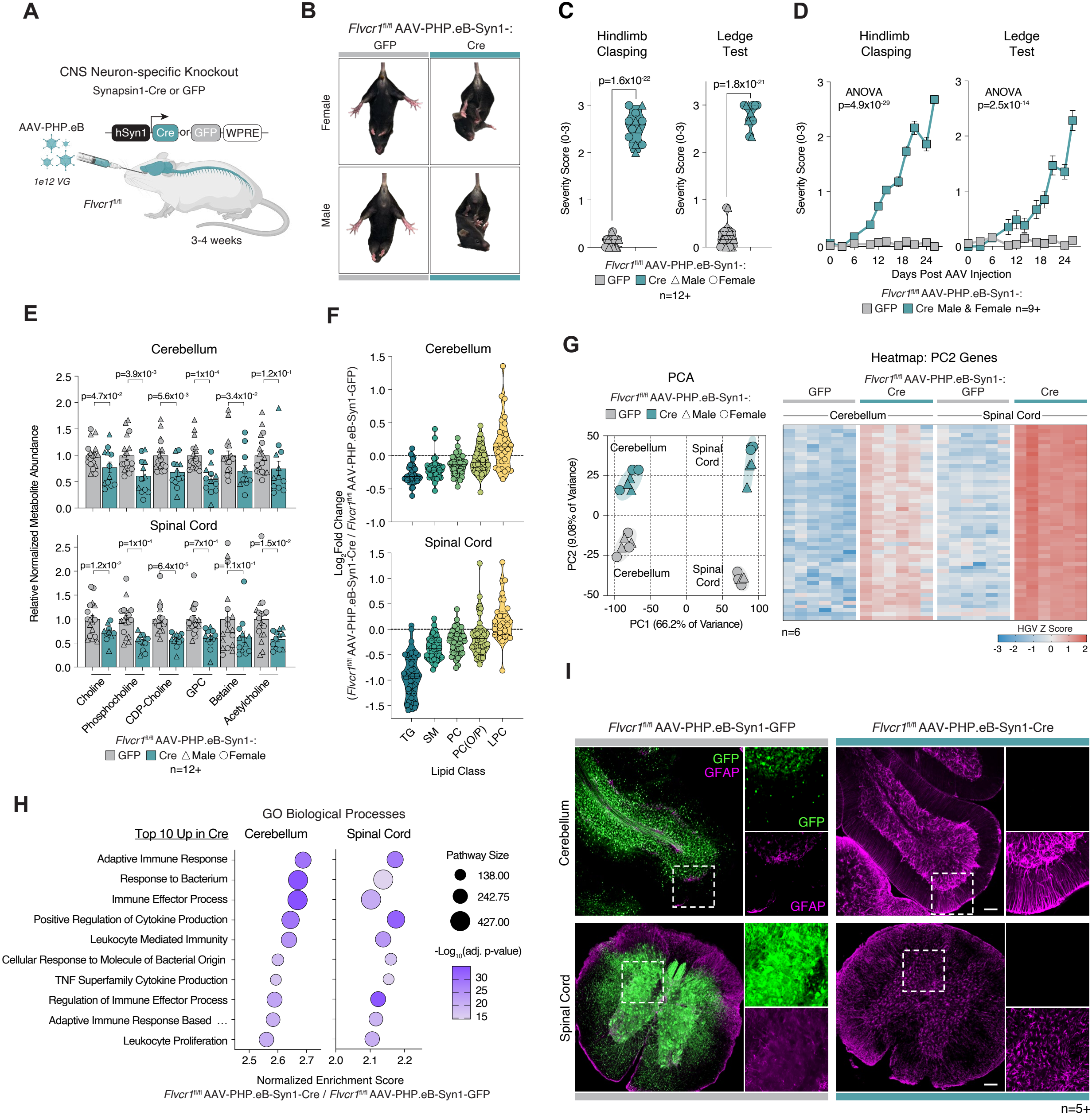
*Flvcr1* ablation specifically in CNS neurons is sufficient to drive ataxia and causes neuroinflammation. **A.** Diagram of viral strategy used to express Cre or GFP (control) in central nervous system (CNS) neurons of *Flvcr1*^fl/fl^ mice using a synapsin-1 promoter and AAV-PHP.eB. **B.** Representative images of AAV-PHP.eB-Syn1-Cre/GFP treated *Flvcr1*^fl/fl^ mice suspended from the tail during a hindlimb clasping test. **C.** Quantification of severity scores from hindlimb clasping and ledge tests performed on *Flvcr1*^fl/fl^ mice after AAV-PHP.eB-Syn1-Cre/GFP treatment. Data represented by truncated violin plots showing all data points with the median and first/third quartiles displayed as solid and dotted lines, respectively. Statistical significance determined by two-tailed unpaired t-test. GFP: n=18 mice, 10 male, 8 female. Cre: n=12 mice, 5 male, 7 female. **D.** Quantification of severity scores from chronological hindlimb clasping and ledge tests performed on *Flvcr1*^fl/fl^ mice after AAV-PHP.eB-Syn1-Cre/GFP treatment as in Figure 3A. Data displayed as Mean ± Standard Error of the Mean for each day behavioral assays were performed. Statistical significance determined by two-way repeated measures ANOVA and p-value for Time x Genotype displayed. GFP: n=9 mice, 5 male, 4 female. Cre: n=10 mice, 5 male, 5 female. **E.** Relative abundance of choline metabolites in the cerebellum and spinal cord of *Flvcr1*^fl/fl^ mice after administration of AAV-PHP.eB-Syn1-Cre/GFP. Mean ± Standard Error of the Mean. Statistical significance determined by two-tailed unpaired t-test. GFP: n=18 mice, 10 male, 8 female. Cre: n=12 mice, 5 male, 7 female. CDP = cytidine diphosphate. GPC=glycerophosphocholine. **F.** Lipidomics in the cerebellum and spinal cord of *Flvcr1*^fl/fl^ mice after administration of AAV-PHP.eB-Syn1-Cre/GFP. Data displayed as truncated violin plots displaying individual lipid species grouped by lipid class – triglyceride (TG), sphingomyelin (SM), phosphatidylcholine (PC), ether-linked phosphatidylcholines (PC(O/P)), and lysophosphatidylcholine (LPC). Data are plotted as AAV-PHP.eB-Syn1-Cre relative to AAV-PHP.eB-Syn1-GFP with dotted line at y=0 denoting median abundance of AAV-PHP.eB-Syn1-GFP treated mice within each tissue. Median log_2_ fold change of PHP.eB-Syn1-Cre mice for each lipid class and tissue represented by solid line on violin plots with first/third quartiles denoted by dotted lines. GFP: n=18 mice, 10 male, 8 female. Cre: n=12 mice, 5 male, 7 female. **G.** Principal component analysis (PCA) of RNA-seq from cerebellum and spinal cord samples of *Flvcr1*^fl/fl^ mice treated with AAV-PHP.eB-Syn1-Cre or AAV-PHP.eB-Syn1-GFP. Heatmap of differentially expressed genes driving principal component 2 (PC2) differences between AAV-PHP.eB-Syn1-Cre and AAV-PHP.eB-Syn1-GFP treated *Flvcr1*^fl/fl^ seen in both cerebellum and spinal cord samples. GFP: n=6 mice, 3 male, 3 female. Cre: n=6 mice, 3 male, 3 female. **H.** Gene set enrichment analysis (GSEA) showing GO Biological Processes positively enriched in *Flvcr1*^fl/fl^ mice treated with AAV-PHP.eB-Syn1-Cre relative to AAV-PHP.eB-Syn1-GFP in both cerebellum and spinal cord. Statistical significance was determined using fGSEA which uses a weighted Kolmogorov-Smirnov running-sum statistic to calculate enrichment scores per pathway followed by p-value estimation by permutation using an adaptive multilevel split Monte Carlo method which are adjusted with Benjamini-Hochberg for multiple testing. **I.** Immunofluorescence staining and confocal microscopy of GFAP and GFP in the cerebellum and spinal cord of *Flvcr1*^fl/fl^ mice after administration of AAV-PHP.eB-Syn1-Cre/GFP. Representative images shown. GFP: n=5, 3 male, 2 female. Cre: n=6, 3 male, 3 female. Scale bar=100µm.

To define the molecular basis of this phenotype, we performed multi-omic profiling of the spinal cord and cerebellum, regions commonly implicated in ataxia^24^ (Extended Data Fig. 3J). Polar metabolomics revealed marked depletion of choline and choline-derived metabolites in both tissues following neuronal *Flvcr1* deletion (Fig. 3E). Lipidomic profiling demonstrated reduced PC and SM, consistent with impaired choline availability (Fig. 3F). Triglycerides (TG) were also decreased (Fig. 3F), whereas cholesterol esters accumulated, particularly in the cerebellum (Extended Data Fig. 5A), a feature reminiscent of Niemann-Pick type C1 models characterized by severe ataxia^25–28^. Notably, multiple lysophosphatidylcholine (LPC) species were enriched in neuronal *Flvcr1* deficient tissues (Fig. 3F), likely due to compensatory reliance on lysosomal choline salvage pathways^29–32^. To define global transcriptional changes, we also performed RNA sequencing of the spinal cord and cerebellum from CNS neuron-specific *Flvcr1* knockout mice and controls (Fig. 3G; Extended Data Fig. 5B). Among the differentially upregulated genes were *Gfap* and *Cd68*, markers of astrocyte and microglial activation, respectively (Extended Data Fig. 5C; Supplementary Table 3). Of note, *Cst7*, the most significantly induced transcript in both tissues marks a dysfunctional microglial state associated with neurodegeneration, including Alzheimer’s disease (Extended Data Fig. 5C)^33–36^. Gene set enrichment analysis revealed strong activation of inflammatory pathways in neuronal *Flvcr1* deficient tissues, including adaptive immune response and cytokine production (Fig. 3H). Immunostaining confirmed marked GFAP upregulation and astrocytosis in the cerebellum and spinal cord, consistent with neuroinflammation (Fig. 3I). In contrast, downregulated transcripts were enriched for pathways involved in dendrite morphogenesis and neurotransmitter synthesis (Extended Data Fig. 5D; Supplementary Table 3). We found no evidence of cell death in cerebellum or spinal cord, suggesting that the neuroinflammation we observe is not due to neuronal death (Extended Data Fig. 5E). Given the prominent role of Purkinje cells in motor coordination, we asked whether *Flvcr1* loss specifically in these neurons contributed to the ataxic phenotype. Using the same AAV strategy with a Purkinje cell specific promoter, we observed significant motor coordination defects in mice lacking *Flvcr1* in Purkinje cells (Extended Data Fig. 5F-I). These mice, however, do not fully recapitulate the pan CNS-neuronal *Flvcr1* knockout mice, suggesting that Purkinje cells are not the only neuron involved in ataxia caused by *Flvcr1* loss. Collectively, these analyses establish that neuronal *Flvcr1* loss disrupts choline metabolism and lipid homeostasis in the central nervous system, driving neuroinflammation and ataxia.

FLVCR1 has previously been proposed to transport heme in several studies^20–23^. To formally test whether neuronal choline insufficiency underlies the ataxic phenotype of upon *Flvcr1* loss, we designed a genetic complementation experiment. Apart from FLVCR1/2, the only well-characterized high affinity choline transporter is SLC5A7 (CHT1)^37–39^, which functions at the presynaptic plasma membrane of cholinergic neurons to mediate choline reuptake following acetylcholine hydrolysis (Fig. 4A). We generated CNS neuron-specific AAVs expressing Cre together with SLC5A7 or GFP and injected them into *Flvcr1*^fl/fl^ mice (Fig. 4A). Both SLC5A7 and GFP were robustly expressed in the spinal cord and cerebellum by respective AAVs (Fig. 4B). Additionally, the efficiency of Cre recombination was indistinguishable in *Flvcr1*^fl/fl^ mice injected with either AAV (Extended Data Fig. 6A). Strikingly, neuronal expression of SLC5A7 rescued the ataxia of CNS-neuron *Flvcr1* knockout mice (Fig. 4C,D; Supplementary Video 3). This complete rescue strongly argues that choline deficiency as a result of *Flvcr1* loss is causative of the ataxia phenotype. We next tested whether exogenous choline supplementation also could ameliorate disease. Indeed, daily intraperitoneal choline administration partially improved hindlimb clasping but failed to rescue ledge or rotarod performance, indicating that the transport of choline across the blood brain barrier into the CNS parenchyma may be limiting, even in the context of supraphysiological doses of choline (Extended Data Fig. 6B-H). Together, these findings demonstrate that neuronal choline insufficiency underlies the pathophysiology of FLVCR1 deficiency and suggest potential therapeutic avenues for patients with FLVCR1-associated ataxia.

**Figure 4.**
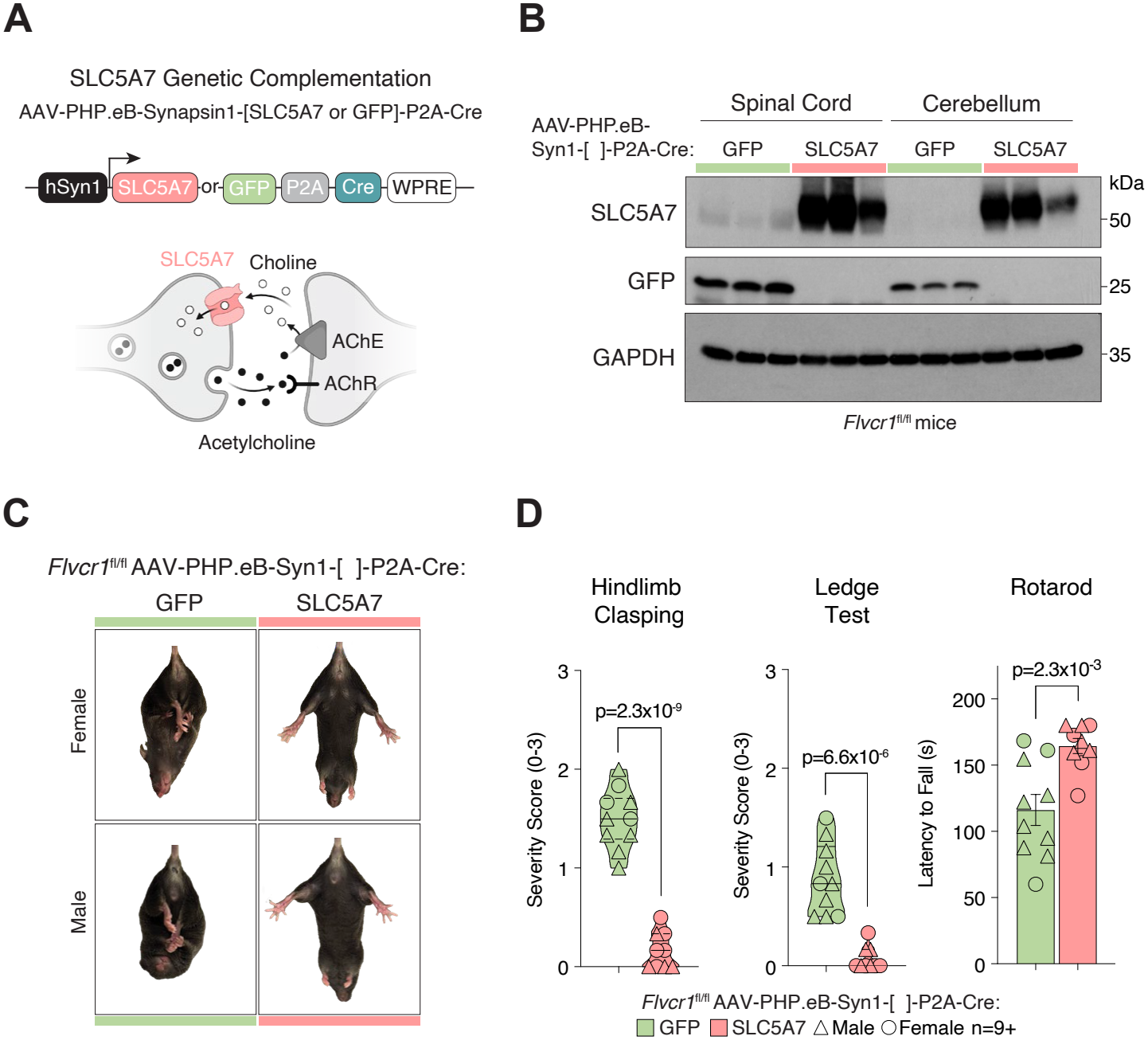
Restoration of choline availability in neuronal *Flvcr1* knockout mice rescues ataxia. **A.** Schematic for viral strategy used to express SLC5A7 or GFP (control) in tandem with Cre expression in neurons of the central nervous system using AAV-PHP.eB-Syn1. Below, diagram of physiological function of SLC5A7 in choline reuptake from the neuronal synapse of cholinergic neurons. AChR: acetylcholine receptor. AChE: acetylcholinesterase. 1e12 VG were retro-orbitally injected into *Flvcr1*^fl/fl^ mice aged 3-4 weeks. **B.** Immunoblotting of indicated proteins in lysates of the spinal cord and cerebellum of *Flvcr1*^fl/fl^ mice after administration of AAV-PHP.eB-Syn1-[SLC5A7 or GFP]-P2A-Cre. **C.** Representative images of AAV-PHP.eB-Syn1-[SLC5A7 or GFP]-P2A-Cre treated *Flvcr1*^fl/fl^ mice suspended from the tail during a hindlimb clasping test. **D.** Quantification of severity scores from hindlimb clasping and ledge tests performed on *Flvcr1*^fl/fl^ mice after AAV-PHP.eB-Syn1-[SLC5A7 or GFP]-P2A-Cre administration. Data represented by truncated violin plots showing all data points with the median and first/third quartiles displayed as solid and dotted lines, respectively. Statistical significance determined by two-tailed unpaired t-test. GFP: n=10 mice, 7 male, 3 female. SLC5A7: n=9 mice, 5 male, 4 female. **E.** Quantification of rotarod performance in *Flvcr1*^fl/fl^ mice after AAV-PHP.eB-Syn1-[SLC5A7 or GFP]-P2A-Cre administration (max latency to fall of 180 seconds). Mean ± Standard Error of the Mean. Statistical significance determined by two-tailed unpaired t-test. GFP: n=10 mice, 7 male, 3 female. SLC5A7: n=9 mice, 5 male, 4 female.

Our findings presented here may have implications for more common human diseases such as neurodegeneration. In humans and preclinical mouse models, increased dietary choline has been described as a prognostically favorable modifier of Alzheimer’s disease^40–44^. Here, we describe a link between impaired choline metabolism in neurons and severe neuroinflammation. The precise mechanistic connection between these two phenomena remains to be resolved in future work. One possibility is that the increased LPC we observed in the CNS of mice lacking neuronal *Flvcr1* is causing immune activation. Indeed, LPC has been described as a “find-me” signal for phagocytic cells^45,46^. Additionally, it remains to be seen whether the neuroinflammation seen in mice lacking *Flvcr1* is a cause or consequence of ataxia. While we demonstrate that neuronal choline is limiting in *Flvcr1* knockout mice for ataxic phenotypes, which downstream metabolite(s) of choline is responsible remains to be seen. Future work will undoubtedly rely on careful modulation of specific enzymes involved in choline metabolism to tease apart causality of specific metabolite(s). Finally, our work provides strong evidence as to the physiological substrate of FLVCR1. FLVCR1 was first described as a heme exporter^20–23^. We^8,9^ and others^5–7^ more recently proposed that FLVCR1 was a choline transporter which could also transport ethanolamine in cell-based assays, given its structural similarity to choline. Here, our study strongly argues that choline is the physiologically relevant substrate of FLVCR1. In summary, our description of the physiological consequences of cell-type specific choline deprivation in combination with a map of choline metabolism *in vivo* provide new evidence into the organismal function of this essential nutrient with broad implications for health and disease.

## METHODS

### Mice

Animal studies were performed according to a protocol approved by the Institutional Animal Care and Use Committee (IACUC) at The Rockefeller University (Protocol 24062-H) or the Icahn School of Medicine at Mount Sinai (Protocol IACCR202600000313). Animals were kept in specific-pathogen-free rooms maintained at room temperature (22 ± 2 °C) and 20-40% humidity. Animals were housed on a standard 12-h light-dark cycle (light 07:00 to 19:00) in ventilated caging with corn cob bedding and paper nesting material with *ad libitum* access to water and food (PicoLab Rodent Diet #5053: 13% fat/kcal, 62% carbohydrate/kcal, 25% protein/kcal, unless stated otherwise). *Flvcr1*^fl/fl^ and *Flvcr1*^fl/fl^ Mx-Cre^+/-^ mice backcrossed to a C57BL/6J background were kindly provided by Janis Abkowitz. As previously described^23^, these mice have loxP sites in the introns surrounding exon 3 of *Flvcr1* which successfully knocks out the gene upon Cre recombination^8^. We then bred *Flvcr1*^fl/fl^ mice (lacking Mx-Cre) to commercially available Rosa26^CreERT2^ mice (B6.129-*Gt(ROSA)26Sor^tm1(cre/ERT2)Tyj^/*J; JAX stock #008463)^47^ to generate *Flvcr1*^fl/fl^ Rosa26^CreERT2^ mice. Wild-type C57BL6/J mice (JAX stock #000664) were also used in this study as were *Flvcr1*^wt/wt^ Rosa26^CreERT2^ mice which were generated by crossing C57BL6/J and Rosa26^CreERT2^ mice. The mouse strains used for specific experiments are detailed in the figure legends and in corresponding methods below. Both male and female mice were used for all experiments and sexes of individual animals are denoted in the figures.

### Genotyping

Mice were genotyped at the *Flvcr1* locus using the following primers: P1R: 5’-CAATAGACATTTAACACCCC-3’; P2F: 5’-CAAGAGTTCTATCTGGAACC-3’; and P3F3: 5’-CCTGCCTTGAGATAGCTGC-3’. From this reaction, PCR products at 374bp, 468bp, and 674bp correspond to *Flvcr1* wildtype, floxed, and knockout alleles, respectively. Cre was genotyped via Transnetyx Automatic Genotyping or by using the following primers generating a band at 275bp: CreF: 5’-TCGCAAGAACCTGATGGAC-3’ and CreR2: 5’-GTGAAACAGCATTGCTGTCACTT-3’.

For both genotyping reactions, Green GoTaq 2X Mastermix (Promega #M7122) was used with the following PCR conditions: 2 minutes 94°C, 35 cycles of 30 seconds 94°C, 1 minute 60°C, 1 minute 72°C, followed by 2 minutes at 74°C.

### Tamoxifen Administration

Tamoxifen (Cayman #13258 or Selleck #S1238) was dissolved at a concentration of 20mg/mL in corn oil (Millipore Sigma #C8267), protected from light, and incubated overnight at 32°C with orbital shaking. Once in solution, tamoxifen was kept light protected at 4°C for the duration of oral gavage regimen of a given experiment and remade fresh for each subsequent experiment. At 4-7 weeks of age, *Flvcr1*^fl/fl^ Rosa26^CreERT2^ or *Flvcr1*^fl/fl^ Rosa26^CreERT2^ mice were given oral gavage of 200μL 20mg/mL tamoxifen in corn oil (4mg tamoxifen dose) using a feeding needle (Fine Science Tools #18060-20). Mice were given a day to recover and gavaged again two days after first gavage. This cycle was repeated one additional time totaling 3 gavages over the course of 5 consecutive days. During this oral gavage period, mice were given access to water and standard chow (PicoLab Rodent Diet #5053) *ad libitum*. After the final oral gavage, mice were switched to a tamoxifen containing diet (Teklad #130858; 500mg tamoxifen per kg diet) resulting in an estimated daily delivery of 80mg of tamoxifen per kg of mouse bodyweight. Mice were kept on this tamoxifen diet with *ad libitum* access to water for an additional 10 days and then switched back to standard chow. Following this, the period of tamoxifen excretion was presumed 7 days after which mice were handled using standard husbandry practices.

### *In Vivo* Isotope Tracing

Jugular vein catheterization was performed in house as previously described^4,48,49^. Prior to surgery, mice were given a subcutaneous dose of 3.25mg per kg bodyweight Ethiqa XR (Fidelis Animal Health #86084-100-30). Aseptic surgical techniques were used to place a catheter (2 French, 10cm Instech #C20PU-MJV1301) in the right jugular vein of mice anesthetized with 1-4% isoflurane. The catheter was then tunneled under the skin and over the shoulder and connected to a magnetic vascular access button (1 Channel, 25ga Instech #VABM1B/25 or 2 Channel, 25ga Instech #VABM2JB/25R25) implanted in the mid-scapular region. Following surgery, mice were given an intraperitoneal injection of 1mL sterile PBS and access to Hydrogel hydration supplement (Clear H_2_O #70-01-5022). Magnetic aluminum vascular access button caps (Instech #VABM1C-5 or Instech #VAB2JC-5) were used to enable group housing of mice post-operatively. Vascular access buttons were flushed with 100μL of sterile PBS at least once a week to prevent clotting and occlusion of the catheter. Mice were given 7-10 days to recover from surgery and non-absorbable sutures and wound clips were removed prior to infusion experiments. Mice were overnight fasted the day prior to isotope infusion (fast begin at 18:00h) and all infusion studies were performed during the light cycle. Prior to all infusion studies, vascular access buttons/catheters were flushed with 100μL of sterile PBS. Infusion studies were performed in awake, free-moving mice connected to an infusion line with a tether, swivel, and counter-balanced lever arm (Instech #SMCLA, #KVABM1T/25). The infusion line was connected to 1mL leur lock syringe (BD #309628) placed in an infusion pump (New Era Pump Systems #NE-300) with infusate advanced through the line to the point of connection with the mouse. Mice were weighed immediately preceding infusion with infusion rates normalized to body mass. Details of infusion studies are listed below.

[1,2-^13^C_2_]Choline chloride (Cambridge Isotope Laboratories #CLM-548-.01) was diluted to a concentration of 20mM in PBS, pH adjusted to 7.2-7.4 (if needed), sterile filtered, and stored at 4°C prior to infusion studies. 20mM [1,2-^13^C_2_]Choline was infused at a rate of 0.1μL min^-1^ per gram mouse weight. Infusions occurred over a period of 180 minutes.

For plasma time course and terminal tissue choline tracing studies, wildtype C57BL/6 male and female mice were catheterized at 9-10 weeks of age. After surgical recovery, mice were used for plasma time course tracing studies and blood sampled from the tail vein following a single tail snip and serially collected at 0, 30, 60, 90, 120, 150, and 180 minutes of infusion. Tail vein blood was collected using Microvette CB 300 K2E tubes (Sarstedt #16.444.100) and spun at 2000 x g for 5 minutes. Plasma was then immediately collected by micropipette, transferred to a microcentrifuge tube, and flash frozen in liquid nitrogen. The same mice were given at least 3 days to clear previous isotope tracer and were used again for terminal choline tracing studies.

For terminal tracing studies, wildtype C57BL/6 male and female were infused as detailed above and after 180 minutes of infusion quickly euthanized by cervical dislocation. The following tissues were collected within 5-10 minutes, transferred to microcentrifuge tubes, and immediately flash frozen in liquid nitrogen: eye, inguinal white adipose tissue (iWAT), epididymal white adipose tissue (eWAT), quadricep, gastrocnemius, liver, spleen, kidney, small intestine, colon, diaphragm, lung, heart, brown adipose tissue (BAT), pancreas, spinal cord, forebrain (olfactory bulb, cerebral cortex, hippocampus, thalamus, hypothalamus), and hindbrain (midbrain, cerebellum, pons, and medulla). Bone marrow was collected into microcentrifuge tubes from the femur and tibia via pulse centrifugation after cutting the ends of the long bones. Whole blood was collected from the retro-orbital sinus after enucleation and blood cells were pelleted in Microvette CB 300 K2E tubes (Sarstedt #16.444.100) via centrifugation at 2000 x g for 5 minutes. Plasma was removed and blood cells immediately flash frozen in liquid nitrogen. Tissues were stored at -80°C until processed. Of note, for terminal tracing studies in wildtype C57BL/6 mice, spinal cord samples were only collected from female mice.

For terminal choline tracing studies in the *Flvcr1*^fl/fl^Rosa26^CreERT2^ background, mice were catheterized 3 weeks after the tamoxifen excretion period (10-13 weeks of age). One week later, mice were terminally infused with choline tracer for 180 minutes and tissues collected as detailed above.

### Cerebrospinal Fluid (CSF) Collection

Mice were anesthetized with 1-3% isoflurane in oxygen (1L/min) and placed in a stereotaxic frame (Kopf Instruments) with the head flexed downward at an angle of approximately 120° relative to the body. Following a midline skin incision at the back of the neck, the neck muscles were separated by blunt dissection and retracted to expose the cisterna magna. The dura overlying the cisterna magna was carefully punctured with a pulled, tapered glass capillary (0.5mm internal diameter x 100mm; Aadvance Instruments) and CSF (∼5-10µL per mouse) was collected by capillary action. Only samples that were visually clear and free of blood contamination were retained. Samples were immediately flash frozen in liquid nitrogen and stored at -80°C until polar metabolite extraction.

### Tissue Processing and Polar Metabolite Extraction

Flash frozen tissues were stored at -80°C prior to tissue processing and metabolite extraction and kept on dry ice throughout processing into powder or until polar metabolite extraction. The following tissues were pulverized into a fine powder using a ceramic pestle and mortar or Cellcrusher chilled with liquid nitrogen: quadricep, liver, gastrocnemius, heart, spleen, kidney, small intestine, colon, lung, forebrain, hindbrain, and BAT. Respective tissue powders were returned to their original microcentrifuge tubes on dry ice and kept at -80°C until metabolite extraction. Similar volumes of powdered tissue (∼100μL) were transferred to new microcentrifuge tubes and polar metabolites were extracted with 800μL of LC/MS-grade 2:2:1 methanol:acetonitrile:water containing ^15^N and ^13^C fully-labeled amino acid standard (Cambridge Isotope Laboratories #MSK-A2-1.2) followed by 10 minutes of vigorous vortexing at 4°C. Whole blood and bone marrow samples were extracted the same way but without tissue pulverization. For the following tissues, polar metabolites were extracted directly from flash frozen whole tissue using the Omni Bead Ruptor Elite Homogenizer equipped with a cooling hood attachment and Omni BR-Cryo Cooling Unit: eye (single eye), iWAT, eWAT, soleus, diaphragm, spinal cord, and pancreas. Extraction from these tissues using the Bead Ruptor system was performed in 2mL reinforced microtubes containing 2.8mm ceramic beads (Omni #19-628, 3-4 beads per sample) and 800μL of LC/MS-grade 2:2:1 methanol:acetonitrile:water with amino acid standards. After all extraction methods, extracts were spun at 20,817 x g at 4°C for 10 minutes. Supernatants were transferred to a new microcentrifuge tube, dried under nitrogen gas, and stored at -80°C until liquid chromatography-mass spectrometry (LC/MS) was performed.

Polar metabolites were extracted from plasma and cerebrospinal fluid samples using LC/MS-grade 75:25 acetonitrile:methanol containing amino acid standards (9μL extraction buffer per 1μL plasma). Extracts were then vigorously vortexed for 10 minutes at 4°C followed by centrifugation at 20,817 x g for 10 minutes at 4°C. Supernatants were transferred to new microcentrifuge tubes and stored at -80°C until LC/MS.

### Polar Metabolomics

Dried extracts from tissue samples were reconstituted in 150μL of ice cold LC/MS-grade 2:2:1 methanol:acetonitrile:water and kept at 4°C. Extracts from plasma or cerebrospinal fluid samples were thawed on ice and maintained at 4°C. A pooled quality control (QC) sample, consisting of equal aliquots from each sample type, was analyzed periodically throughout the analytical sequence to monitor mass accuracy, chromatographic retention time stability, and internal standard performance.

Samples were analyzed using either an Orbitrap IQ-X or a Q Exactive Plus Orbitrap mass spectrometer, each coupled to a Vanquish ultra-high performance liquid chromatography (UHPLC) system (Thermo Fisher Scientific). Metabolites were separated on a SeQuant ZIC-pHILIC column (150 x 2.1mm, 5μm) with a ZIC-pHILIC guard column (20 × 2.1 mm) maintained at 40°C, using mobile phase A (20mM ammonium carbonate, 0.1% ammonium hydroxide in water, pH 9.3) and mobile phase B (100% acetonitrile). Injection volumes (2 or 5μL) were optimized using pooled QC samples to avoid detector saturation, and samples were maintained at 4°C in the autosampler. The gradient was 90–40% B over 22 min, held at 40% B for 2 min, returned to 90% B, and re-equilibrated for 6 min at a flow rate of 150μL/min. Both mass spectrometers were operated in polarity-switching mode. For the IQ-X, spray voltages were set to 3.0kV (positive) and 2.5kV (negative), with sheath and auxiliary gas flows of 40 and 15 arbitrary units (AU), respectively. The ion transfer tube and vaporizer temperatures were both set to 300°C. MS1 spectra were acquired at a resolution of 120,000 with an automatic gain control (AGC) target of 1.2 × 10□, a maximum injection time of 246ms, and m/z ranges of 55– 275 and 265–875. For the Q Exactive Plus, spray voltages were set to +3.5kV and −2.5kV, with sheath and auxiliary gas flows of 40 and 15 AU, respectively. The ion transfer tube temperature was set to 350°C, and the vaporizer (probe heater) temperature to 250°C. MS1 acquisition was performed at a resolution of 70,000 with an AGC target of 1 × 10□, a maximum injection time of 80ms, and m/z ranges of 55–275 and 200–1000 m/z. External mass calibration was performed weekly using Calibration Solution (Thermo Fisher Scientific).

Relative quantitation of targeted metabolites was performed on Skyline Daily^50^ (version 24.1.1.284). For tissues, metabolite abundances were normalized across samples using endogenous leucine or total ion count to account for differences in biological material and heavy amino acids spiked into extraction buffer to correct for extraction efficiency and sample loading. For plasma and cerebrospinal fluid, metabolite abundance was normalized by volume of sample and heavy amino acids in extraction buffer. For isotope tracing studies, raw isotopologue data were corrected for natural ^13^C abundance based on theoretical calculations using M+0 pool sizes.

### Flux Analysis

The circulatory turnover flux (F_circ_) of choline was calculated as previously described^4^ using the following equation where *R* is the constant rate of infusion into circulation of ^13^C metabolite and *L* is labeled fraction upon reaching steady-state labeling: 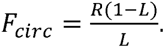 For detailed derivation of equation and model assumptions, please refer to *Hui et al. Nature 2017, Supplementary Note 1*^4^.

Tissue-specific flux of choline derived metabolites was calculated using normalized and natural isotope abundance corrected M+2 levels of choline, acetylcholine, betaine, dimethylglycine, phosphocholine, CDP-choline, and glycerophosphocholine. Within each individual mouse and tissue sample, the M+2 abundance of a choline derived metabolite was divided by the M+2 abundance of choline to calculate flux. These flux values for all choline derived metabolites were averaged across all mice per given tissue to generate average tissue-specific flux.

### Lipidomics

Powdered cerebella and spinal cord samples were weighed into microcentrifuge tubes and extracted in 40μL per mg of tissue of LC/MS grade 2:2:1 methanol:acetonitrile:water via vigorous vortex shaking for 10 minutes at 4°C. Samples were then incubated at -20°C for 2 hours and then centrifuged at 20,817 x g for 10 minutes at 4°C. The supernatant was then transferred to new microcentrifuge tubes and stored at -80°C. The resulting pellet was resuspended in 40μL per mg of original tissue weight in LC/MS grade isopropanol and extracted via vigorous vortex shaking for 10 minutes at 4°C. Isopropanol samples were then incubated at -20°C for 2 hours and then centrifuged at 20,817 x g for 10 minutes at 4°C. The isopropanol supernatants were then transferred to new microcentrifuge tubes and combined at a 1:1 ratio with previously extracted 2:2:1 methanol:acetonitrile:water for each sample. Combined 1:1 isopropanol and 2:2:1 methanol:acetonitrile:water lipid extracts were stored at -80°C until analysis.

As previously described^51^, a Thermo Scientific Vanquish Flex UHPLC system interfaced with a Thermo Scientific Orbitrap ID-X Mass Spectrometer (MS) was used for UHPLC/MS analysis. An Acquity Premier HSS T3 column (2.1 x100mm, 1.8μm) was used for the separation of lipids. The mobile-phase solvents were as follows: solvent A = 10mM ammonium formate, 5μM medronic acid in 5:3:1 water:acetonitrile:2-propanol and solvent B = 10mM ammonium formate in 1:9:90 water:acetonitrile:2-propanol. The column compartment temperature was maintained at 55°C and lipids were eluted using a linear flow gradient at a flow rate of 400μL/minute as follows: 0 minutes, 15% B; 2.5 minutes, 50% B; 2.6 minutes, 57% B; 9 minutes, 70% B; 9.1 minutes, 93% B; 11 minutes, 96% B; 11.1, 100% B; 11.1-12 minutes, 100% B; 12.2 minutes, 15% B; 12.2-16 minutes, 15% B. Data was acquired in both positive and negative ion modes and data analyzed using XCMS^52^, Compound Discoverer (Thermo Fisher), and Skyline^50^. Lipidomics data was normalized across samples by either tissue weight or tissue protein concentration following lipid extraction.

### Behavioral Phenotyping

All behavioral assays were performed on tamoxifen treated *Flvcr1*^fl/fl^ Rosa26^CreERT2^ or *Flvcr1*^wt/wt^ Rosa26^CreERT2^ mice at least 9 weeks after the tamoxifen excretion period. For all AAV experiments, behavioral assays were performed at least 15 days after virus injection.

#### Hindlimb Clasping and Ledge Test

These assays were performed as previously described^11^ with mice scored by two independent observers who were blinded to genotype and/or treatment condition. Severity scores between 0 and 3 were assigned according to guidelines^11^ with each mouse scored three separate times. Scores between observers were averaged per each round of scoring and the averages of each round of scoring averaged to provide a score for each mouse in both assays, separately.

#### Wire Hang Test

Muscle strength was measured by an inverted wire grid hang test^53^. Mice were placed in the center of a wire grid and allowed to fully grasp the wire with all four paws. The grid was then inverted and held at least one foot above a padded surface. The latency to fall (maximum of 60 seconds) was recorded by two independent observers blinded to genotype. Each mouse performed the wire hang test three separate times with latency time and scores averaged as above.

#### Hot Plate Assay

A hotplate analgesia meter (Columbus Instruments #0134-003M) set to 52°C was used to perform the hot plate assay as previously described^54^. After placing mice on the hot plate, latency to respond as evidenced by paw flutter, paw licking, or jumping was timed by two independent observers blinded to genotype. A maximum of 30 seconds was used to minimize pain and distress and latency to respond was averaged between the two observers for each mouse.

#### Open Field Test

General locomotor activity was measured using standard procedures in an open field test, as previously described during the light cycle^53^. Briefly, mice were habituated in the illuminated room where the open field test was performed for at least an hour prior to the test. Mice were placed in clear plexiglass 50 x 50 x 30cm cube with lid for 1 hour and locomotion activity and behaviors automatically tracked by Fusion Software^55^. Up to 8 mice were run at a time in separate arenas with genotypes equally distributed within each run. Between runs, arenas were cleaned with Clidox and thoroughly dried.

#### Rotarod

Motor performance of mice was assessed using an accelerating rotating rod (Acceler. Rota-Rod Jones & Roberts for Mice 7650, Ugo Basile)^56^. Up to five mice of the same sex were placed in separate lanes of the rotarod starting from rest and constantly accelerating in speed throughout the trial. The cumulative time a mouse maintained its balance on the rotarod before falling off was recorded with a maximum latency of 180 seconds. In the AAV experiments, we observed that some mice were unable to maintain motion and balance on the rod but did not fall as they were able to support their bodyweight through consecutive revolutions, likely a function of their younger age and lower body mass compared to tamoxifen treated mice. For that reason, we counted a full passive rotation on the rod as a fall in the AAV experiments. Between mice and trials, the rotarod was thoroughly cleaned with Clidox. A total of three trials were performed and averaged for each mouse.

### Histology of Mouse Retinal Tissue

Procedures were performed as previously described^57^. For histological analysis, marked eyes were fixed in Excalibur’s Alcoholic Z-Fix (Excalibur Pathology), paraffin embedded, sectioned at 4 µm, and stained with hematoxylin and eosin (H&E). Sections were cut along the superior–inferior axis, and the thickness of outer nuclear layer (ONL) and inner nuclear layer (INL) was measured at 300µm intervals from the optic nerve head (ONH) using cross-sectional images in Zeiss Zen Blue software.

### Retina and RPE Flatmount Preparation, Immunostaining, and Confocal Imaging

For immunostaining, eyecups were fixed in 4% paraformaldehyde (PFA) for 1–4 h at room temperature, embedded in agarose (Type II; Fisher Scientific), and vibratome-sectioned at 40 µm. For RPE flat mounts, eyecups were similarly fixed, anterior segments removed, and retinas isolated from the RPE–choroid–sclera (RCS) complex, followed by free-floating antibody staining. The following primary antibodies were used at indicated concentrations: GFAP (DAKO #Z0334, Rabbit, 1:400), Iba1 (Wako #019-19741, Rabbit, 1:500), CD68 (BioLegend #FA-11, Rat, 1:100).

Confocal images were acquired using a Zeiss spinning-disk Observer Z1 microscope and processed for presentation in Adobe Photoshop (v25.9) and Illustrator (v28.5). Quantification was performed in ImageJ using a single optical slice per Z-stack. Retinal areas were outlined and measured, GFAP-positive processes were manually traced to quantify number and length, and Iba1- and CD68-positive cells were manually counted. Data were normalized to 10 µm² for flat-mount Iba1 and CD68 analyses and to 1000 µm retinal length for GFAP quantification.

### Peripheral Blood Counts

Using a 5mm lancet, peripheral blood was collected from the submandibular vein of tamoxifen treated *Flvcr1*^fl/fl^ Rosa26^CreERT2^ mice 13-14 weeks after the tamoxifen excretion period. Blood counts and additional parameters were obtained from a veterinary hematology analyzer (Antech ElementHT5). Standard reference ranges for counts and parameters displayed in figures were obtained from educational material from DLAM Pathology & Laboratory Medicine Services at UCLA based on product literature from Drew Scientific, Inc. (2005).

### Choline Supplementation

Tamoxifen naïve *Flvcr1*^fl/fl^ Rosa26^CreERT2^ mice aged 3-4 weeks began daily choline supplementation or control treatment 5 days prior to AAV administration. Choline bitartrate (Sigma Aldrich #C1629) was dissolved in PBS at a concentration of 15mg/mL, adjusted to pH 7.2, and sterile filtered. Sterile PBS was used as a vehicle control. Mice were weighed and IP injected daily with appropriate volume of 15mg/mL choline solution (or vehicle control) to achieve a 150mg/kg dosing. Daily injections of choline or vehicle occurred throughout the entirety of rescue experiments.

For choline supplementation experiments in *Flvcr1*^wt/wt^ (wildtype C57BL/6J) mice, 4-week-old treatment naïve mice were given a single IP bolus of 150mg/kg choline or vehicle control (as described above) and blood sampled from the tail vein following a single tail snip and serially collected at 0, 15, 30, 60, 120, and 240 minutes after injection. Tail vein blood was collected using Microvette CB 300 K2E tubes (Sarstedt #16.444.100) and spun at 2000 x g for 5 minutes. Plasma was then immediately collected by micropipette, transferred to a microcentrifuge tube, and flash frozen in liquid nitrogen. These same mice continued to receive daily IP injections of 150mg/kg choline or vehicle for 3 weeks until collection of cerebrospinal fluid, spinal cord, and cerebellum for metabolomics.

### AAV Design and Administration

Pre-packaged AAV-PHP.eB-Synapsin-Cre and AAV-PHP.eB-Synapsin-GFP viruses were purchased from SignaGen Laboratories at a titer >1e^13^ VG/mL (SignaGen #SL116012, #SL116009). AAV-PHP.eB-Synapsin-SLC5A7-P2A-Cre or AAV-PHP.eB-Synapsin-GFP-P2A-Cre vectors were custom designed and cloned by SignaGen using the cDNA of human SLC5A7^8^. AAV-PHP.eB-Pcp2-Cre and AAV-PHP.eB-Pcp2-GFP vectors were custom designed by SignaGen based on the widely used Purkinje cell specific Pcp2-Cre mice^58^. Construct maps are available upon request. Pre-packaged viruses of these vectors were also produced by SignaGen Laboratories and delivered at a titer >1e^13^. AAV was administered retro-orbitally with an insulin syringe to tamoxifen naïve *Flvcr1*^fl/fl^ Rosa26^CreERT2^ or *Flvcr1*^wt/wt^ Rosa26^CreERT2^ mice at 3-4 weeks of age. As previously described, AAV-PHP.eB capsids were engineered to effectively cross the blood brain barrier and transduce the central nervous system^59–61^. Cell type specific promoters, Synapsin1 and Pcp2, ensure Cre or GFP expression only in transduced neurons or Purkinje cells, respectively. Depending on the experiment, a total of 5e^11^ or 1e^12^ VG of each virus was delivered to mice retro-orbitally in a total of 200μL diluted in PBS. Figures or figure legends contain details pertaining to each respective AAV experiment.

### Brain and Spinal Cord Immunofluorescence Staining and Confocal Microscopy

Mice were put under deep anesthesia using a ketamine and xylazine mixture in normal saline (200mg/kg and 20mg/kg, respectively). Immediately thereafter, mice were perfused with 25mL of ice cold PBS followed by 25mL of 4% paraformaldehyde (PFA) in PBS. The brain and spinal cord were then removed and fixed overnight in 4% PFA at 4°C protected from light. Fixed tissues were then washed in PBS and stored at 4°C in 30% sucrose in PBS until processing.

Brain and spinal cord tissues were sectioned on a cryostat using OCT medium at a thickness of 40µm. Sections were stored at -20°C in non-freezing cryoprotectant solution composed of the following (v/v): 50% ethylene glycol (Sigma Aldrich #324558), 20% glycerol (Sigma Aldrich #G5516), 6% 10x PBS, and 24% ddH_2_O^62^.

#### For GFAP Staining

Sections were washed three times in room temperature PBS and then permeabilized using 0.3% Triton X-100 in PBS for 10 minutes. Blocking was performed with 5% normal donkey serum diluted in 0.3% Triton X-100 PBS for 1 hour at room temperature. Primary antibody staining (GFAP, Invitrogen #13-0300, 1:100, Rat) was performed in 1% normal donkey serum 0.3% Triton X-100 PBS overnight at 4°C. Following 3 washes with PBS, secondary antibody staining (Anti-rat AlexaFluor 568, Invitrogen #A11077, 1:500) was performed for 1 hour at room temperature. After 3 additional washes with PBS, sections were mounted on slides with coverslips using VECTASHIELD HardSet Antifade mounting medium (Vector Labs #H-1400) and sealed with nail polish. GFP signal from AAV-PHP.eB-Syn1-GFP was preserved throughout fixation and staining and therefore was detected without the need for antibody staining. For all experimental groups, both tissue types were stained without primary antibody but with secondary antibody as negative controls to assess true staining. Slides were imaged with a Nikon A1R MP multiphoton microscope with confocal modality using a Nikon Plan Apo λ 10x objective. Displayed images are the maximum projection of z-stacks and processed with Nikon NIS-Elements Denoise.ai software^63^.

#### For NeuN, Calbindin, and Cleaved Caspase 3 Staining

Sections were washed three times in room temperature PBS then incubated in Liberate Antibody Binding (L.A.B) Solution (Polysciences #24310) for 20 minutes at room temperature. Sections were then washed for 5 minutes in PBS and permeabilized using 0.3% Triton X-100 in PBS for 10 minutes. Blocking was performed with 5% of 1:1 normal donkey serum and normal goat serum diluted in 0.3% Triton X-100 PBS for 1 hour at room temperature. Primary antibody staining of Purkinje cells (Calbindin, AF647 Conjugated, SantaCruz #sc-365360 AF647, 1:100, Mouse), neurons (NeuN, Abcam #ab279297, 1:100, Rat), and cell death (Cleaved Caspase 3, Cell Signaling Technology #9664, 1:100, Rabbit) was performed in 1% of 1:1 normal donkey serum and normal goat serum diluted in 0.3% Triton X-100 PBS overnight at 4°C. Following 3 washes with PBS, secondary antibody staining (Anti-rat AlexaFluor 488, Invitrogen #A11008, 1:500 and Anti-Rabbit AlexaFluor 568, Invitrogen #A11077, 1:500) was performed for 1 hour at room temperature. After 3 additional washes with PBS, sections were mounted on slides with coverslips using ProLong Gold Antifade mounting medium (Invitrogen #P36934) and sealed with nail polish. For all experimental groups, all tissue types were stained without primary antibody but with secondary antibody as negative controls to assess true staining. Slides were imaged with a Zeiss LSM 980 laser-scanning confocal microscope using a 20x objective. Displayed images are the maximum projection of z-stacks. For positive control of cleaved caspase 3 staining, the cortex of a PS19 mouse model of neurodegeneration was used. The tauopathy PS19 mouse model carries a P301S mutation in the human MAPT gene under a murine prion promoter. This model is widely used to study tau-driven neurodegenerative disease, such as tauopathies and frontotemporal dementia (FTD), as it recapitulates key features of human disease. Mice shown here were sacrificed at 9-10 months of age when late-stage disease is present and indicated by high phosphor-tau accumulation, significant neurodegeneration, and cognitive defects.

### Immunoblotting

Immunoblotting was performed as previously reported^8^. Powdered cerebella or spinal cords were lysed in transmembrane buffer (10mM Tris-HCl pH 7.4, 150mM NaCl, 1mM EDTA, 1% Triton X-100, 2% SDS, 0.1% CHAPS) supplemented with protease inhibitors (EMD Millipore #535140). Lysates were sonicated, centrifuged at 20,817 x g, and supernatant quantified for total protein using a BCA Protein Assay Kit (Thermo Fisher #23227). Samples were resolved on a 10-20% Tris-Glycine gel (Invitrogen #XP10205BOX) and transferred to PVDF membrane (EMD Millipore #1PVH00010) in CAPS buffer (10mM CAPS, 10% ethanol). Primary antibody incubation was performed overnight at 4°C (SLC5A7 Santa Cruz #sc-33713, GFP Millipore #SAV1305545, GAPDH Genetex #GTX627408) and secondary antibody incubation performed at room temperature for 1 hour (anti-mouse IgG-HRP CST #7076). Washes were performed with 0.1% Tween-20 tris buffered saline and blots developed using ECL chemiluminescence (Perkin Elmer #NEL105001EA or Cytiva #RPN2232) and autoradiography films (Thomas Scientific #1141J52).

### RNAseq and qPCR

Total RNA was extracted from powdered cerebella, spinal cords, or liver using a RNeasy Kit (Qiagen #74106) according to manufacturer’s recommendations. RNA quantity was determined using a Nanodrop (Life Technologies) and RNA integrity assessed by Agilent Tapestation.

For qPCR, cDNA was reverse transcribed from total RNA using a LunaScript RT SuperMix Kit (NEB #E3010) following the manufacturer’s protocol. qPCR was then performed using cDNA, SYBR Green Universal Master Mix (Applied Biosystems #4039155), a QuantStudio 6 Flex Real-Time PCR System (Thermo Scientific), and the following primers: *Flvcr1*_Mouse_Exon3_F: 5’-ATCTGGAACCTGTGCAGAAACA-3’; *Flvcr1*_Mouse_Exon3_R: 5’-ATTGAATAAAATGCTCCAGTCATGAT-3’; β-Actin_Mouse_F: 5’-GGC TGTATTCCCCTCCATCG-3’; β-Actin_Mouse_R: 5’-CCAGTTGGTAACAATGCCATGT-3’. Relative mRNA levels were calculated using the ΔΔCT method with β-Actin as a loading control.

RNAseq was performed on the cerebella and spinal cords of CNS-neuron specific *Flvcr1* knockout mice and controls at 21 days after AAV injection, when ataxia phenotypes are clearly present. RNAseq was performed by Genewiz (Azenta Life Sciences) following Poly(A) selection and standard library preparation. Libraries were sequenced using an Illumina NovaSeq in a 2×150bp paired-end configuration. Count matrices were generated from the raw fastq files by pseudoalignment to the reference genome (GRCm38/mm10) using Salmon^64^ and loaded into R with tximport. After sample normalization and variance stabilization, differentially expressed genes were called through the limma-voom pipeline^65^. The log_2_FC and p-values computed for all genes by limma-voom were used as inputs for pathway analysis using the fGSEA implementation^66^. The displayed top 10 GO Biological processes up and down in Cre samples were determined by identifying the first ten GO terms to appear in both tissue types when ranked by positive and negative normalized enrichment scores, respectively.

### Quantification and Statistical Analysis

Statistical analysis was performed with built-in statistics tools in Prism 10 (GraphPad Software). Statistical details of experiments including exact statistical test used, n, exact p value, and definitions of center and dispersion measurements can be found in the figures and/or figure legends.

## DATA AVAILABILITY

All data are available in this Letter or its Supplementary Information. RNAseq data have been deposited at Gene Expression Omnibus (GEO) under accession number GSE317664. Polar metabolomics data have been deposited at Metabolomics Workbench. Any additional information needed to reanalyze the data reported in this study is available from the lead contacts upon request. Source data are provided with this manuscript.

## CODE AVAILABILITY

This manuscript does not report original code.

## ACKNOWLEDGMENTS

We thank all members of the Birsoy and Kenny laboratories for discussion and helpful suggestions. We thank Janis L. Abkowitz for providing the *Flvcr1*^fl/fl^ mouse model and Mary Beth Hatten for the use of the rotarod. We also thank Catalina Echeverri of The Rockefeller University Comparative Bioscience Center (CBC) for assisting us in mastering jugular vein catheterization and vascular access button placement. Data were generated by the Proteomics Resource Center (RRID: SCR_017797) at The Rockefeller University. Some figures were generated using BioRender.com.

## CONTRIBUTIONS

Conceptualization, T.C.K and K.B.; methodology, T.C.K, B.C., A.K., A.G.Y, L.Z., Z.Z, E.K., F.K.S, C.S.M, K.C., G.P; investigation, T.C.K, J.W., D.R., B.U., N.D., K.W., M.G., K.K., N.R., J.-Z.C., C.-H.S.; formal analysis, T.C.K., J.W., A.M., K.C.; writing, T.C.K. and K.B.; funding acquisition, T.C.K, C.-HS, and K.B.

---

**Extended Data Fig. 1.**
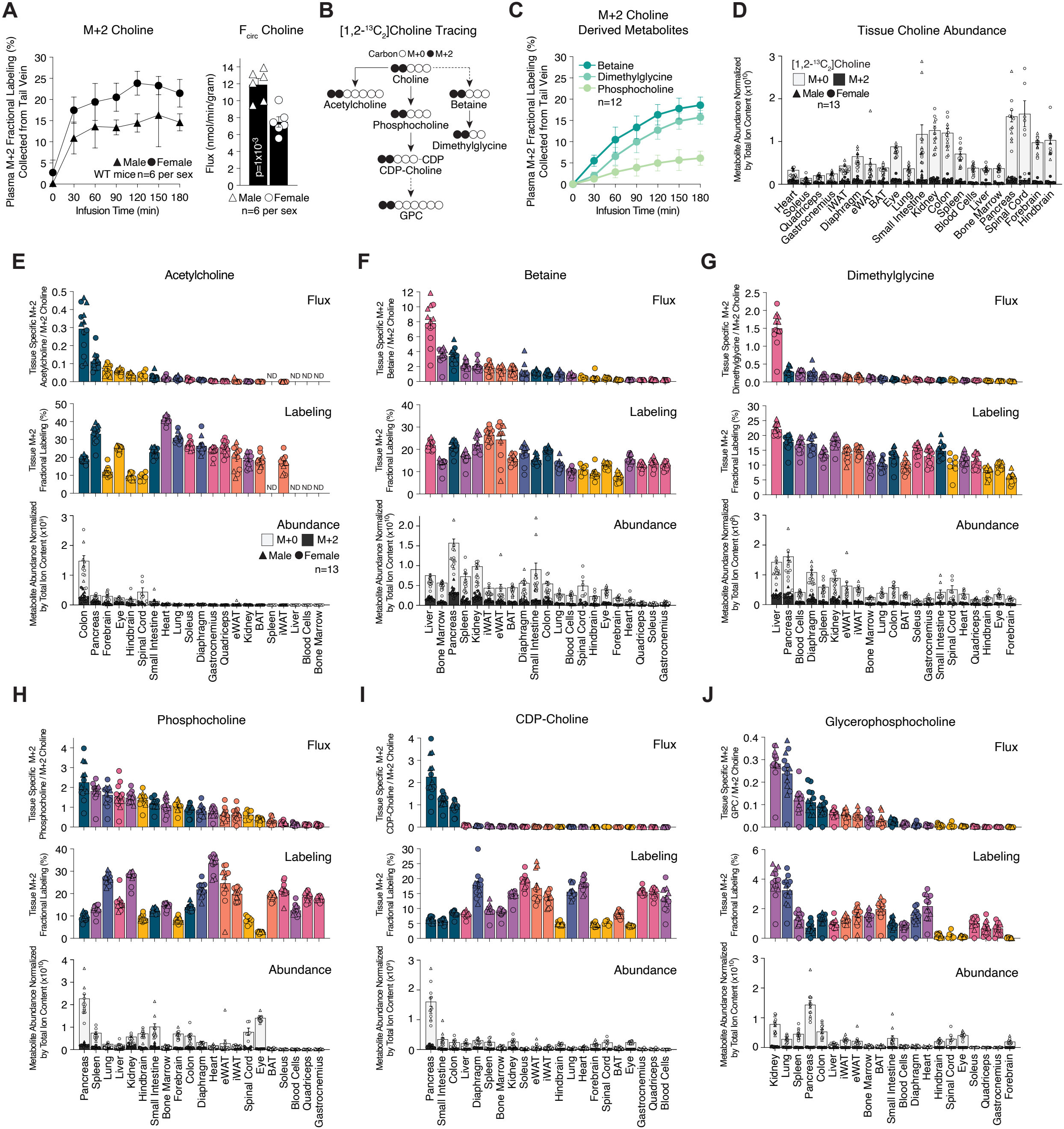
Mapping choline metabolism and flux *in vivo* across 20+ murine tissues using stable isotope tracing. **A.** Fractional labeling of M+2 choline in the plasma of wildtype C57BL/6 mice infused with M+2 choline at indicated timepoints. Curves are separately plotted by sex of mice. Mean ± Standard Deviation. F_circ_ Choline calculated from t=180 minute timepoint separately for male and female mice. Mean ± Standard Error of the Mean. Statistical significance determined by two-tailed unpaired t-test. n=12 mice, 6 male, 6 female, unless noted. t=30 minutes n=11 mice, 5 male, 6 female. **B.** Schematic of isotopologue labeling from M+2 choline. CDP = cytidine diphosphate. GPC = glycerophosphocholine. **C.** Fractional labeling of M+2 betaine, dimethylglycine, and phosphocholine in the plasma of wildtype C57BL/6 mice infused with M+2 choline at indicated timepoints. Mean ± Standard Deviation. n=12 mice, 6 male, 6 female, unless noted. t=30 minutes n=11 mice, 5 male, 6 female. **D.** Tissue abundance of unlabeled (M+0) and labeled (M+2) choline across tissues of wildtype C57BL/6 mice after 180 minutes of intravenous infusion of M+2 choline. Mean ± Standard Error of the Mean. n=13 mice, 6 male, 7 female, unless noted. Spinal cord only collected from female mice (n=7). eWAT n=12 mice, 6 male, 6 female. BAT = brown adipose tissue. iWAT = inguinal white adipose tissue. eWAT = epididymal white adipose tissue. **E.** Flux, fractional M+2 labeling, and total (M+0, M+2) abundance of acetylcholine, **F.** betaine, **G.** dimethylglycine, **H.** phosphocholine, **I.** CDP-choline, **J.** glycerophosphocholine across tissues of wildtype C57BL/6 mice after 180 minutes of intravenous infusion of M+2 choline. Mean ± Standard Error of the Mean. n=13 mice, 6 male, 7 female, unless noted. Spinal cord only collected from female mice (n=7). eWAT n=12 mice, 6 male, 6 female. ND: not detected.

**Extended Data Fig. 2.**
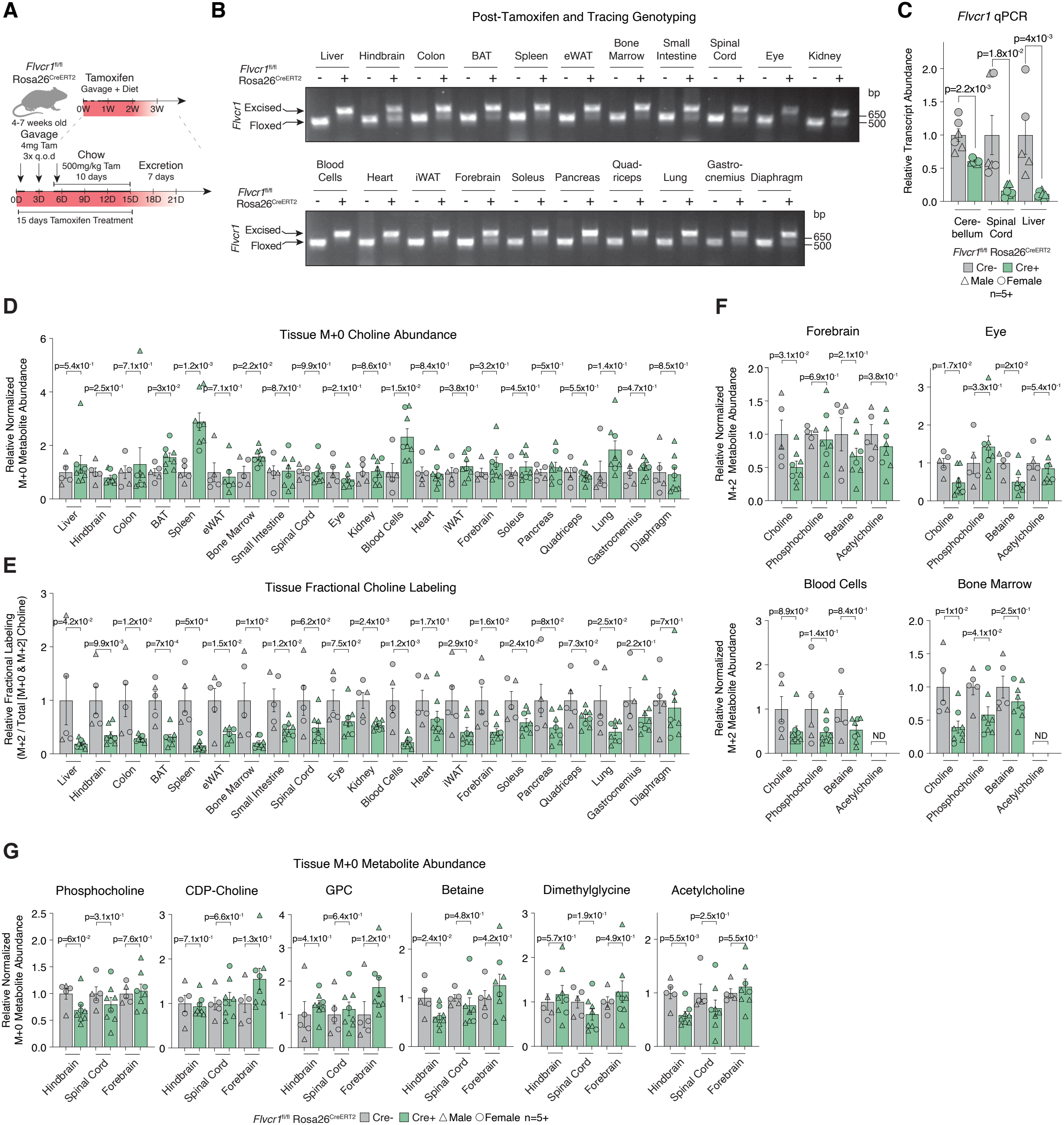
Whole-body deletion of *Flvcr1* in mice postnatally impairs choline transport and metabolism. **A.** Schematic and timeline for tamoxifen treatment regimen used on *Flvcr1*^fl/fl^ Rosa26^CreERT2^ mice. **B.** *Flvcr1* genotyping in tissues of *Flvcr1*^fl/fl^ Rosa26^CreERT2^ mice after tamoxifen treatment, surgery, and choline tracing as in Figure 2A. BAT = brown adipose tissue. iWAT = inguinal white adipose tissue. eWAT = epididymal white adipose tissue. **C.** Quantitative PCR (qPCR) of relative *Flvcr1* transcript levels normalized to housekeeping gene in cerebellum, spinal cord, and liver of *Flvcr1*^fl/fl^ Rosa26^CreERT2^ mice after tamoxifen treatment. Mean ± Standard Error of the Mean. Statistical significance determined by two-tailed unpaired t-test. Cerebellum and Spinal Cord: Cre-: n=6 mice, 3 male, 3 female. Cre+: n=6 mice, 3 male, 3 female. Liver: Cre-: n=5 mice, 3 male, 2 female. Cre+: n=7 mice, 5 male, 2 female. **D.** Relative M+0 choline abundance and **E.** Relative M+2 choline fractional labeling in tissues of *Flvcr1*^fl/fl^ Rosa26^CreERT2^ mice after 180 minutes of intravenous infusion of M+2 Choline. Mean ± Standard Error of the Mean. Statistical significance determined by two-tailed unpaired t-test. Cre-: n=5 mice, 2 male, 3 female. Cre+: n=8 mice, 6 male, 2 female, unless noted. eWAT Cre+: n=6 mice, 4 male, 2 female. **F.** Relative M+2 abundance of choline and downstream metabolites in the forebrain, eye, blood cells, and bone marrow of *Flvcr1*^fl/fl^ Rosa26^CreERT2^ mice after 180 minutes of intravenous infusion of M+2 Choline. Mean ± Standard Error of the Mean. Statistical significance determined by two-tailed unpaired t-test. Cre-: n=5 mice, 2 male, 3 female. Cre+: n=8 mice, 6 male, 2 female, unless noted. ND=not detected. **G.** Relative M+0 abundance of choline-related metabolites in hindbrain, spinal cord, and forebrain of *Flvcr1*^fl/fl^ Rosa26^CreERT2^ mice after 180 minutes of intravenous infusion of M+2 Choline. Mean ± Standard Error of the Mean. Statistical significance determined by two-tailed unpaired t-test. Cre-: n=5 mice, 2 male, 3 female. Cre+: n=8 mice, 6 male, 2 female, unless noted. CDP = cytidine diphosphate. GPC = glycerophosphocholine.

**Extended Data Fig. 3.**
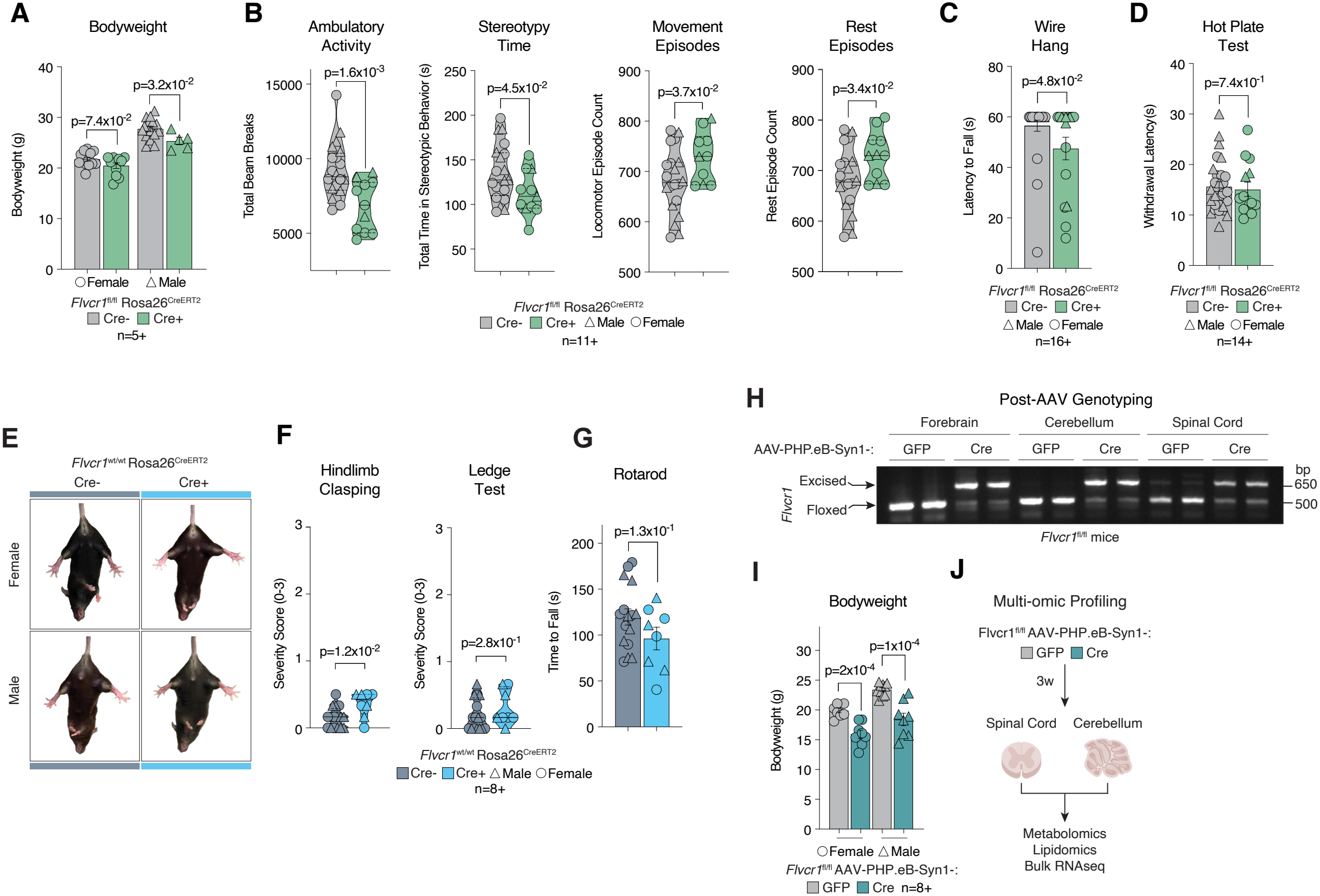
Whole-body or CNS neuron *Flvcr1* knockout mice develop severe ataxia. **A.** Bodyweights of *Flvcr1*^fl/fl^ Rosa26^CreERT2^ mice after tamoxifen administration concomitant with behavioral assays (10 weeks post-tamoxifen excretion period). Mean ± Standard Error of the Mean. Statistical significance determined by two-tailed unpaired t-test. Cre-: n=28 mice, 15 male, 13 female. Cre+: n=16 mice, 5 male, 11 female. **B.** Quantification of open field test assay parameters from tests performed on *Flvcr1*^fl/fl^ Rosa26^CreERT2^ mice after tamoxifen administration. Data represented by truncated violin plots showing all data points with the median and first/third quartiles displayed as solid and dotted lines, respectively. Statistical significance determined by two-tailed unpaired t-test. Cre-: n=20 mice, 9 male, 11 female. Cre+: n=11 mice, 3 male, 8 female. **C.** Results of wire hang test performed on *Flvcr1*^fl/fl^ Rosa26^CreERT2^ mice after tamoxifen administration (max latency to fall of 60 seconds). Mean ± Standard Error of the Mean. Statistical significance determined by two-tailed unpaired t-test. Cre-: n=28 mice, 15 male, 13 female. Cre+: n=16 mice, 5 male, 11 female. **D.** Results of hot plate test performed on *Flvcr1*^fl/fl^ Rosa26^CreERT2^ mice after tamoxifen administration (max latency of 30 seconds). Mean ± Standard Error of the Mean. Statistical significance determined by two-tailed unpaired t-test. Cre-: n=28 mice, 15 male, 13 female. Cre+: n=14 mice, 3 male, 11 female. **E.** Representative images of *Flvcr1*^wt/wt^ Rosa26^CreERT2^ mice suspended from the tail during a hindlimb clasping test after tamoxifen administration. **F.** Quantification of severity scores from hindlimb clasping, ledge, and **G.** rotarod tests (max latency to fall of 180 seconds) performed on *Flvcr1*^wt/wt^ Rosa26^CreERT2^ mice after tamoxifen administration. Data represented by truncated violin plots showing all data points with the median and first/third quartiles displayed as solid and dotted lines, respectively. For rotarod, Mean ± Standard Error of the Mean. Statistical significance determined by two-tailed unpaired t-test. Cre-: n=16 mice, 8 male, 8 female. Cre+: n=8 mice, 4 male, 4 female. **H.** *Flvcr1* genotyping in forebrain, cerebellum, and spinal cord of *Flvcr1*^fl/fl^ mice after administration of AAV-PHP.eB-Syn1-Cre/GFP. **I.** Bodyweights of *Flvcr1*^fl/fl^ mice 19 days after administration of AAV-PHP.eB-Syn1-Cre/GFP. Mean ± Standard Error of the Mean. Statistical significance determined by two-tailed unpaired t-test. GFP: n=18 mice, 10 male, 8 female. Cre: n=16 mice, 8 male, 8 female. **J.** Diagram of sample types and experimental conditions used for multi-omic analysis of *Flvcr1*^fl/fl^ mice after administration of AAV-PHP.eB-Syn1-Cre/GFP.

**Extended Data Fig. 4.**
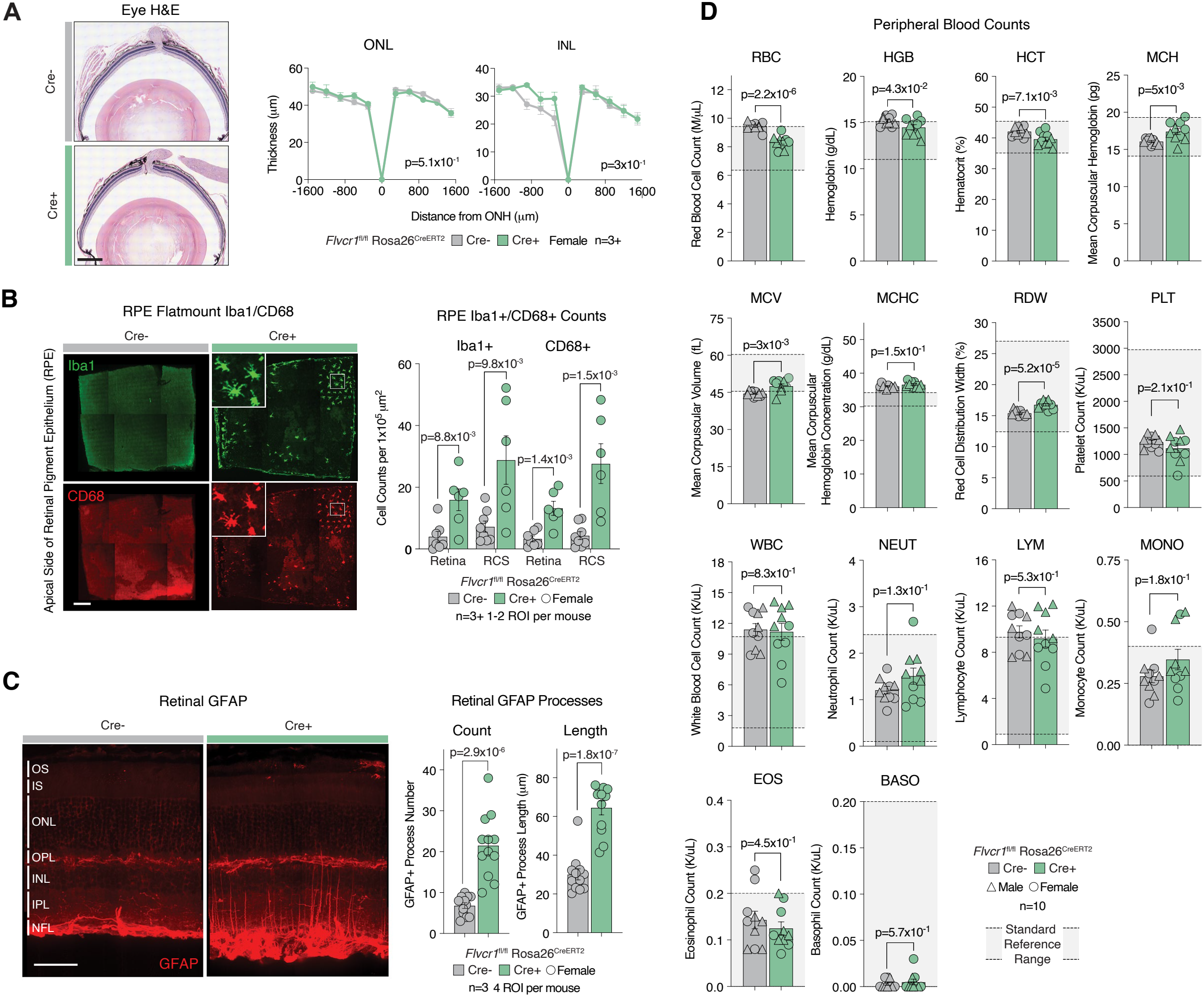
Mice lacking *Flvcr1* develop retinitis but maintain normal hematopoiesis. **A.** Representative Hematoxylin & Eosin (H&E) stained sections of eyes from *Flvcr1*^fl/fl^ Rosa26^CreERT2^ mice after tamoxifen administration (18 weeks post-tamoxifen excretion period). Thickness of the outer nuclear layer (ONL) and the inner nuclear layer (INL) from the optic nerve head (ONH) are shown. Mean ± Standard Error of the Mean. Statistical significance determined by repeated measures two-way ANOVA and p-value for genotype x distance plotted. Cre-: n=4 mice, all female. Cre+: n=3 mice, all female. Scale bar=500µm. **B.** Representative confocal images of Iba1 and CD68 staining on retinal pigment epithelium choroid-sclera (RCS) flatmounts from *Flvcr1*^fl/fl^ Rosa26^CreERT2^ mice after administration of tamoxifen. Quantification of Iba1+ and CD68+ cells in the retina and RCS. Mean ± Standard Error of the Mean. Statistical significance determined by two-tailed unpaired t-test. Cre-: n=4 mice, all female. Cre+: n=3 mice, all female. 1 or 2 regions of interest (ROI) per mouse. Data points represent individual ROIs. Scale bar=200µm. **C.** Representative confocal images of GFAP staining in the retina. Outer segment (OS), inner segment (IS), outer nuclear layer (ONL), outer plexiform layer (OPL), inner nuclear layer (INL), inner plexiform layer (IPL), and nerve fiber layer (NFL). Quantification of GFAP+ process number and length in retina. Mean ± Standard Error of the Mean. Statistical significance determined by two-tailed unpaired t-test. Cre-: n=3 mice, all female. Cre+: n=3 mice, all female. One eye per mouse, 2 central and 2 peripheral retina regions of interest (ROI) per eye. Data points represent individual ROIs. Scale bar=50µm. **D.** Peripheral blood counts from *Flvcr1*^fl/fl^ Rosa26^CreERT2^ mice after tamoxifen administration. Mean ± Standard Error of the Mean. Statistical significance determined by two-tailed unpaired t-test. Cre-: n=10 mice, 5 male, 5 female. Cre+: n=10 mice, 5 male, 5 female. Abbreviations and acronyms defined in y-axes of respective graphs.

**Extended Data Fig. 5.**
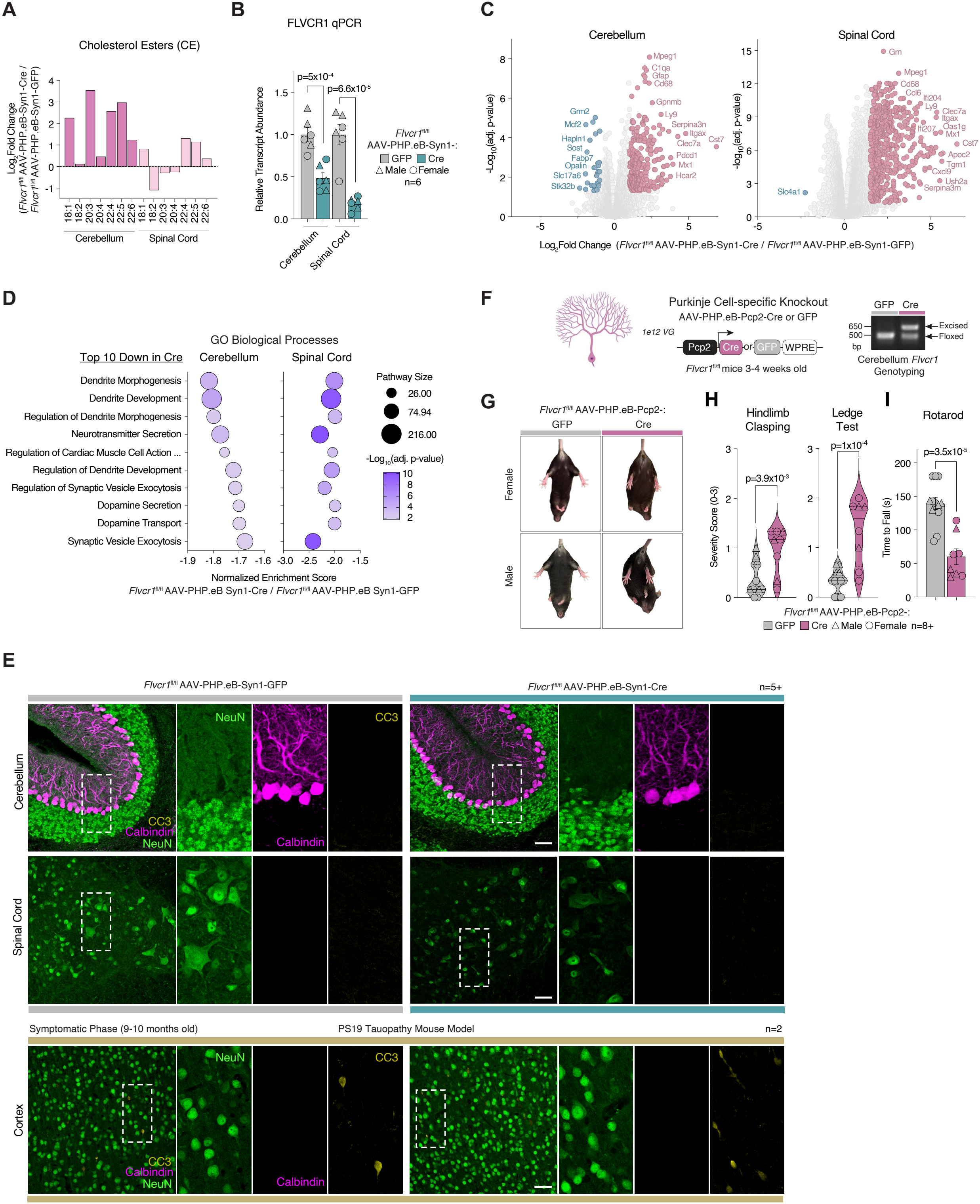
Neuronal basis of ataxia in *Flvcr1* knockout mice. **A.** Lipidomics in the cerebellum and spinal cord of *Flvcr1*^fl/fl^ mice after administration of AAV-PHP.eB-Syn1-Cre/GFP. Data are plotted as AAV-PHP.eB-Syn1-Cre relative to AAV-PHP.eB-Syn1-GFP with dotted line at y=0 denoting median abundance of AAV-PHP.eB-Syn1-GFP treated mice within each tissue. Individual cholesterol ester species displayed and represent mean log_2_ fold change of each species in PHP.eB-Syn1-Cre mice. GFP: n=18 mice, 10 male, 8 female. Cre: n=12 mice, 5 male, 7 female. **B.** Quantitative PCR (qPCR) of relative *Flvcr1* transcript levels normalized to housekeeping gene in cerebellum and spinal cord of *Flvcr1*^fl/fl^ mice after administration of AAV-PHP.eB-Syn1-Cre/GFP. Mean ± Standard Error of the Mean. Statistical significance determined by two-tailed unpaired t-test. GFP: n=6 mice, 3 male, 3 female. Cre: n=6 mice, 3 male, 3 female. **C.** Volcano plots from RNAseq highlighting significant differentially expressed genes in the cerebellum and spinal cord of mice after administration of AAV-PHP.eB-Syn1-Cre/GFP. Significance determined as -Log_10_(adj. p-value)>1.3 and Log_2_Fold Change ≤-1 or ≥1. GFP: n=6 mice, 3 male, 3 female. Cre: n=6 mice, 3 male, 3 female. Statistical significance was determined using an empirical Bayes moderated two-sided t-test on voom normalized data via the limma package and adjusted with Benjamini-Hochberg for multiple testing. **D.** Gene set enrichment analysis (GSEA) showing GO Biological Processes negatively enriched in *Flvcr1*^fl/fl^ mice treated with AAV-PHP.eB-Syn1-Cre relative to AAV-PHP.eB-Syn1-GFP in both cerebellum and spinal cord. Statistical significance was determined using fGSEA which uses a weighted Kolmogorov-Smirnov running-sum statistic to calculate enrichment scores per pathway followed by p-value estimation by permutation using an adaptive multilevel split Monte Carlo method which are adjusted with Benjamini-Hochberg for multiple testing. **E.** Immunofluorescence staining and confocal microscopy of NeuN (neurons), Calbindin (Purkinje cells), and cleaved caspase 3 (CC3; cell death) in the cerebellum and spinal cord of *Flvcr1*^fl/fl^ after administration of AAV-PHP.eB-Syn1-Cre/GFP or cortex of PS19 mice during late-stage disease (9-10 months old). Representative images shown. GFP: n=5, 3 male, 2 female. Cre: n=6, 3 male, 3 female. PS19 mice: n=2, both female. Scale bar=50µm. **F.** Diagram of viral strategy used to express Cre or GFP (control) in Purkinje cells of *Flvcr1*^fl/fl^ mice using a Pcp2 promoter and AAV-PHP.eB. *Flvcr1* genotyping in cerebellum of *Flvcr1*^fl/fl^ mice after administration of AAV-PHP.eB-Pcp2-Cre/GFP. **G.** Representative images of AAV-PHP.eB-Pcp2-Cre/GFP treated *Flvcr1*^fl/fl^ mice suspended from the tail during a hindlimb clasping test. **H.** Quantification of severity scores from hindlimb clasping and ledge tests performed on *Flvcr1*^fl/fl^ mice after AAV-PHP.eB-Pcp2-Cre/GFP administration. Data represented by violin plots showing all data points with the median and first/third quartiles displayed as solid and dotted lines, respectively. Statistical significance determined by two-tailed unpaired t-test. GFP: n=12 mice, 4 male, 8 female. Cre: n=8 mice, 4 male, 4 female. **I.** Results from rotarod of *Flvcr1*^fl/fl^ mice after AAV-PHP.eB-Pcp2-Cre/GFP administration (max latency to fall of 180 seconds). Mean ± Standard Error of the Mean. Statistical significance determined by two-tailed unpaired t-test. GFP: n=12 mice, 4 male, 8 female. Cre: n=8 mice, 4 male, 4 female.

**Extended Data Fig. 6.**
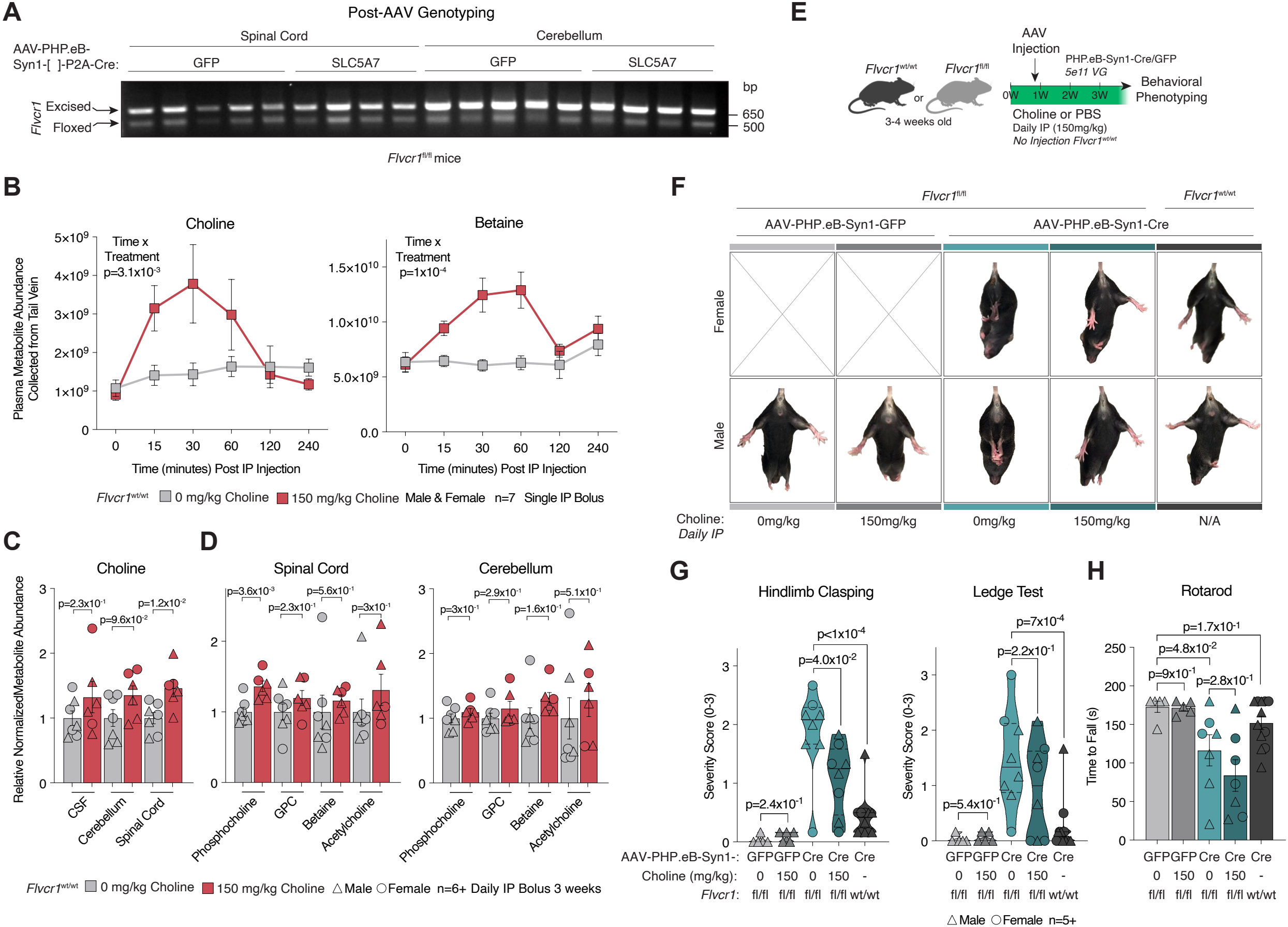
Choline is limiting in the neurons of *Flvcr1* knockout mice. **A.** *Flvcr1* genotyping in the spinal cord and cerebellum of *Flvcr1*^fl/fl^ mice after administration of AAV-PHP.eB-Syn1-[SLC5A7 or GFP]-P2A-Cre. **B.** Plasma levels of choline and betaine in wildtype C57BL/6 mice at indicated timepoints after a single bolus of 150mg/kg choline or equal volume PBS control (0mg/kg choline). Data displayed as Mean ± Standard Error of the Mean for each timepoint. Statistical significance determined by two-way ANOVA and p-value for Time x Treatment displayed. PBS: n=7 mice, 3 male, 4 female. 150mg/kg choline: n=7 mice, 4 male, 3 female, unless noted. t=240 minutes, n=6 mice, 4 male, 2 female. **C.** Relative metabolite abundance in cerebrospinal fluid (CSF), cerebellum, or spinal cord after 3 weeks of daily IP injections of 150mg/kg choline or PBS. **D.** Relative metabolite abundance in spinal cord or cerebellum after 3 weeks of daily IP injections of 150mg/kg choline or PBS. Mean ± Standard Error of the Mean. Statistical significance determined by two-tailed unpaired t-test. PBS: n=7 mice, 3 male, 4 female. 150mg/kg choline: n=6 mice, 4 male, 2 female. **E.** Schematic and timeline for treatment of *Flvcr1*^fl/fl^ mice with daily IP injection of choline (150mg/kg) or PBS followed by administration of AAV-PHP.eB-Syn1-Cre/GFP. *Flvcr1*^wt/wt^ mice were also administered AAV-PHP.eB-Syn1-Cre but did not receive any IP injections. All mice underwent behavioral phenotyping together. **F.** Representative images of *Flvcr1*^fl/fl^ mice treated with AAV-PHP.eB-Syn1-Cre/GFP and daily choline/PBS IP or *Flvcr1*^wt/wt^ mice treated with AAV-PHP.eB-Syn1-Cre suspended from the tail during a hindlimb clasping test. As denoted by X, no female mice were in the cohorts of *Flvcr1*^fl/fl^ mice administered AAV-PHP.eB-Syn1-GFP and treated with PBS or choline. **G.** Quantification of severity scores from hindlimb clasping and ledge tests performed on *Flvcr1*^fl/fl^ or *Flvcr1*^wt/wt^ mice after AAV-PHP.eB-Syn1-Cre/GFP treatment and daily choline/PBS injection. Data represented by truncated violin plots showing all data points with the median and first/third quartiles displayed as solid and dotted lines, respectively. Statistical significance determined by two-tailed unpaired t-test. For *Flvcr1*^fl/fl^ mice – GFP+PBS: n=5 mice, all male. GFP+Choline: n=5 mice, all male. Cre+PBS: n=8 mice, 5 male, 3 female. Cre+Choline: n= 8 mice, 4 male, 4 female. For *Flvcr1*^wt/wt^ mice – Cre: n=12 mice, 7 male, 5 female. **H.** Rotarod test results from *Flvcr1*^fl/fl^ or *Flvcr1*^wt/wt^ mice after AAV-PHP.eB-Syn1-Cre/GFP treatment and daily choline/PBS injection (max latency to fall of 180 seconds). Mean ± Standard Error of the Mean. Statistical significance determined by two-tailed unpaired t-test. For *Flvcr1*^fl/fl^ mice – GFP+PBS: n=5 mice, all male. GFP+Choline: n=5 mice, all male. Cre+PBS: n=7 mice, 5 male, 2 female. Cre+Choline: n= 7 mice, 3 male, 4 female. For *Flvcr1*^wt/wt^ mice – Cre: n=12 mice, 7 male, 5 female.

**Supplementary Video 1. Behavioral phenotyping of *Flvcr1*^fl/fl^ Rosa26^CreERT2^ mice after tamoxifen administration.**

**Supplementary Video 2. Behavioral phenotyping of *Flvcr1*^fl/fl^ mice after AAV-PHP.eB-Syn1-Cre/GFP administration.**

**Supplementary Video 3. Behavioral phenotyping of *Flvcr1*^fl/fl^ mice after AAV-PHP.eB-Syn1-SLC5A7/GFP-P2A-Cre administration.**

**Supplementary Table 1. Multi-tissue statistical analysis of choline isotope tracing in *Flvcr1^fl/fl^* Rosa26^CreERT2^ mice.**

**Supplementary Table 2. Plasma polar metabolomics of fasted *Flvcr1^fl/fl^* Rosa26^CreERT2^ mice.** Comparison is *Flvcr1*^fl/fl^ Rosa26^CreERT2^ + minus *Flvcr1*^fl/fl^ Rosa26^CreERT2^ -. Positive log_2_fold change in metabolite level indicates enrichment in Cre+ (*Flvcr1* knockout) mice and vice-versa.

**Supplementary Table 3. Differential gene expression and GSEA in the cerebellum and spinal cord of *Flvcr1*^fl/fl^ mice after AAV-PHP.eB-Syn1-Cre/GFP administration.** All analyses are *Flvcr1*^fl/fl^ AAV-PHP.eB-Syn1-Cre minus *Flvcr1*^fl/fl^ AAV-PHP.eB-Syn1-GFP. Positive log_2_fold change in gene expression or positive normalized enrichment score in GSEA is enriched in Cre samples and vice-versa.

